# Asymmetric Integration of Perceptual and Conceptual Dimensions in Visual Object Recognition

**DOI:** 10.64898/2026.12.19.775413

**Authors:** Linlin Shang, Lu-Chun Yeh, Cheng-Ta Yang

## Abstract

Object recognition relies on both perceptual and conceptual information, yet how they interact and whether this depends on the conceptual level remain unclear. In two experiments, we crossed shape (perceptual) with animacy (superordinate level) or object identity (basic level). Behavioural modelling tested how the two dimensions interacted in attention, representations and decisions. Results showed that the two dimensions were interdependent but the relative weight depended on the conceptual level. At the superordinate level, perceptual dimension received more attentional weight and dominated representations. At the basic level, conceptual dimension received more attentional weight, but neither dimension dominated representations. In decisions, the interaction varied across participants. Artificial neural network representations provided converging evidence that superordinate-level recognition relied on the perceptual dimension but failed to capture the shift in weighting across levels. Computational models of vision thus need to reweight perceptual and conceptual dimensions across conceptual levels, as human recognition does.

---

Real-world object recognition relies on a complex interplay between perceptual and conceptual dimensions ^1,2^. Although these dimensions frequently covary in natural environments, they are fundamentally distinct. Consider searching for a lost cat on the streets: a stray dog remains a plausible distractor because it overlaps with the target across both perceptual (e.g., four-legged, fluffy) and conceptual (e.g., the same animate categories) dimensions, making it difficult to reject. In contrast, an unrelated object such as a trash bin that differs across both dimensions can be rapidly dismissed. However, a fundamental question remains open in contemporary cognitive science: How do perceptual and conceptual dimensions interact during object recognition, and does their relative contribution depend on how finely objects are categorized? Resolving this interplay is crucial for understanding how human visual system seamlessly bridges sensory input with conceptual knowledge.

Previous studies have shown that perceptual and conceptual dimensions each predict object memory ^3^ and guide search ^4,5^. When people search for a target among distractor objects, categorically similar distractors attract more attention, especially when they are also perceptually similar ^4^. Similarly, when people search memory for a target, distractors perceptually dissimilar to the memorized items or from a different category are rejected quickly, without detailed comparison with each item ^5–8^. These studies show that both dimensions influence memory and search, and further work has shown that the two dimensions interact ^2,9^. However, how they interact remains unclear, in particular whether this interaction changes when the conceptual distinction narrows from a superordinate category to a specific object identity.

Several findings suggest that the interaction between these two dimensions may change. The relative importance of the two dimensions differs between perception and memory. Specifically, when people see an object, perceptual features are processed before conceptual features, but when people recall the object from memory, conceptual features are retrieved first ^10^. It also depends on how memory is tested. High-level perceptual features predict how well an object is remembered when memory is tested with pictures but not with words, whereas conceptual features predict memory in both cases ^3^. The relationship between the two dimensions may likewise change with the conceptual level. Object concepts are organized hierarchically, from broad superordinate categories to basic and subordinate categories ^11,12^. Basic-level categories often correspond more closely to visual structure than superordinate categories, because their members often share characteristic shapes and parts^11,13^. The two dimensions may therefore be harder to separate at the basic level, and the way they interact may change when the conceptual distinction narrows from a superordinate category to a basic-level object identity.

Here, we addressed how perceptual and conceptual dimensions interact during object recognition, and whether this interaction changes with the conceptual level. We crossed a perceptual dimension defined by visual shape with a conceptual dimension defined either by animacy at the superordinate level in Experiment 1 or by object identity at the basic level in Experiment 2. In each experiment, participants memorized two images and then judged a probe in two tasks (Fig. 1). In the first task, participants judged whether a probe was new, and systems factorial technology (SFT) ^14–16^ was used to test whether the two dimensions facilitate or inhibit each other. In the second task, participants judged whether the probe was congruent or incongruent with the memorized images on each dimension, and general recognition theory (GRT-wIND) ^17,18^ was used to test whether the two dimensions interact in representations, in decisions or in both, and whether one dimension influences the other more strongly than the reverse. GRT, however, describes the representation as a whole, whereas visual processing unfolds across a hierarchy, from relatively local features in early stages to increasingly complex object representations in later stages ^19,20^. Deep neural networks trained for object recognition show a similar hierarchy across their layers ^19,20^. We therefore used ResNet-50 ^21^ to examine the representation at a finer grain, testing whether distances between the probe and the memorized images in each layer predicted human accuracy and RT, and whether this relationship differed between conceptual levels. Together, these analyses test whether this relationship between the two dimensions is fixed or depends on the conceptual level, and whether a fixed, image-computable model can capture it.

**Fig. 1.**
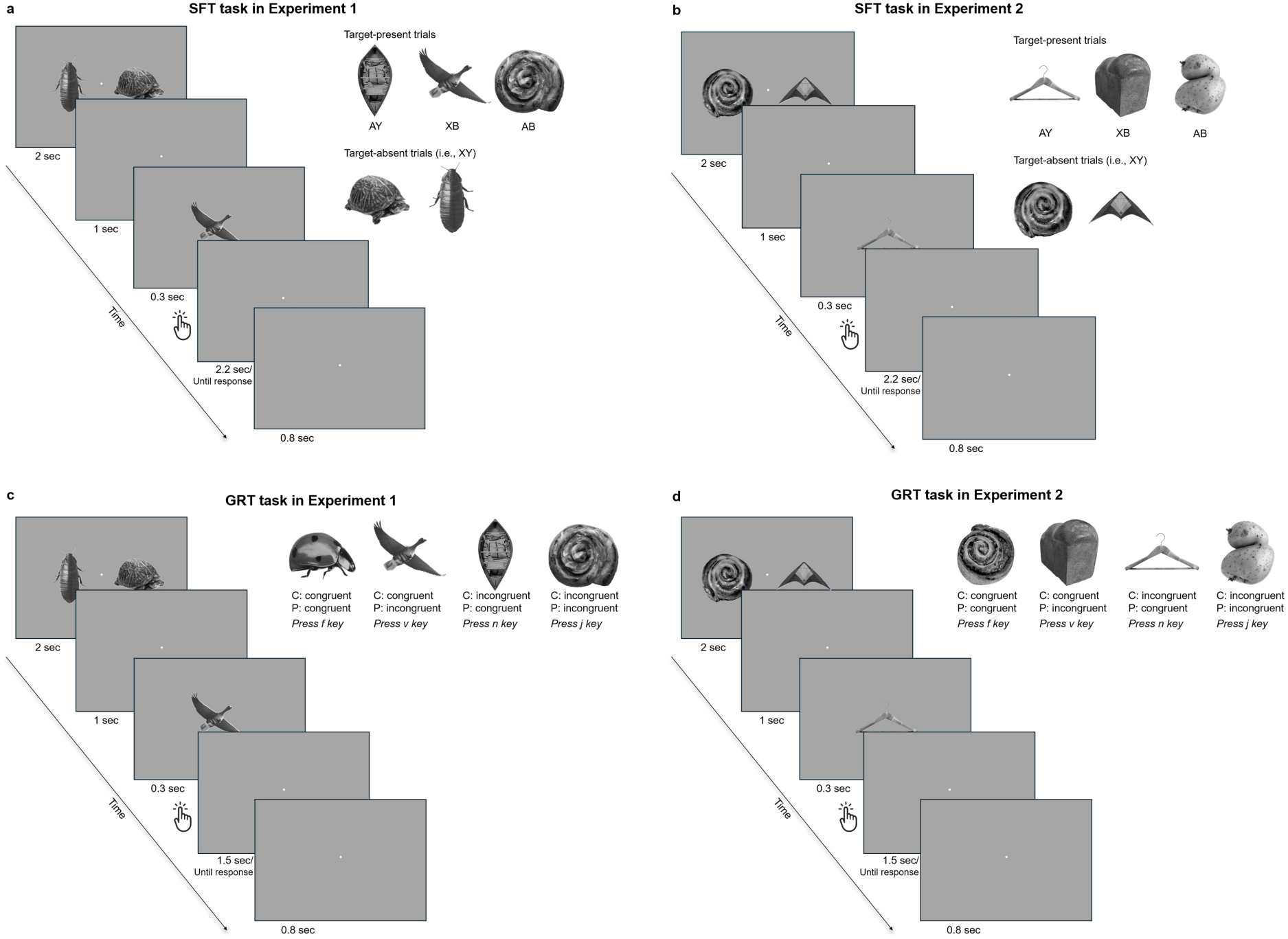
Procedures for the SFT and GRT tasks in both experiments. a, b, Search-for-new visual short-term memory task used for the SFT analysis in Experiment 1 (a) and Experiment 2 (b). Participants memorized two memorized images and judged whether a subsequent probe was new or not. New probes (target-present trials, f key) contained a novelty signal on the conceptual dimension only (AY), on the perceptual dimension only (XB), or on both dimensions (AB). AY and XB were the single-dimension conditions, and AB was the redundant-dimension condition. In the XY condition (target-absent trials), the probe was identical to one of the memorized images and required an old response (j key). **c, d,** Four-choice visual short-term memory matching task used for the GRT analysis in Experiment 1 (c) and Experiment 2 (d). Participants classified whether the probe was congruent or incongruent with the memorized images on the conceptual (C) and perceptual (P) dimensions, producing four response categories: CC, CI, IC and II. The first letter indicates conceptual congruency and the second indicates perceptual congruency. The conceptual dimension was animacy (superordinate level) in Experiment 1 and object identity (basic level) in Experiment 2; the task structures and condition definitions were otherwise the same in the two experiments. Presentation durations and fixed response mappings are shown in each panel, and the response keys for the four GRT categories are shown in c and d. Panels are arranged in the order of the analyses; participants completed the GRT task before the SFT task in both experiments (see Methods).

## Results

### SFT revealed departures from independent parallel processing towards limited capacity at both conceptual levels

We first asked whether the perceptual and conceptual dimensions are processed independently or whether they facilitate or inhibit each other. In the search-for-new task (Fig. 1a, b), participants memorized two images and judged whether a subsequent probe was new. A new probe differed from the memorized images on the conceptual dimension only (AY), on the perceptual dimension only (XB) or on both dimensions (AB). Old probes (XY), which were identical to one of the memorized images, were not analysed, because we focused on how new probes were processed.

#### Image distances, accuracy and RTs: Identity changes affected overall appearance, but concept-only probes remained the hardest to detect

To check whether the two dimensions varied independently in the stimuli, we measured the distance between the probe and the memorized images in shape and in overall appearance (Fig. 2a, b; Methods; Supplementary Table 1). The shape manipulation was confirmed in both experiments. A conceptual change hardly affected appearance at the superordinate level, whereas at the basic level a change in object identity affected appearance more than a change in shape did.

**Fig. 2.**
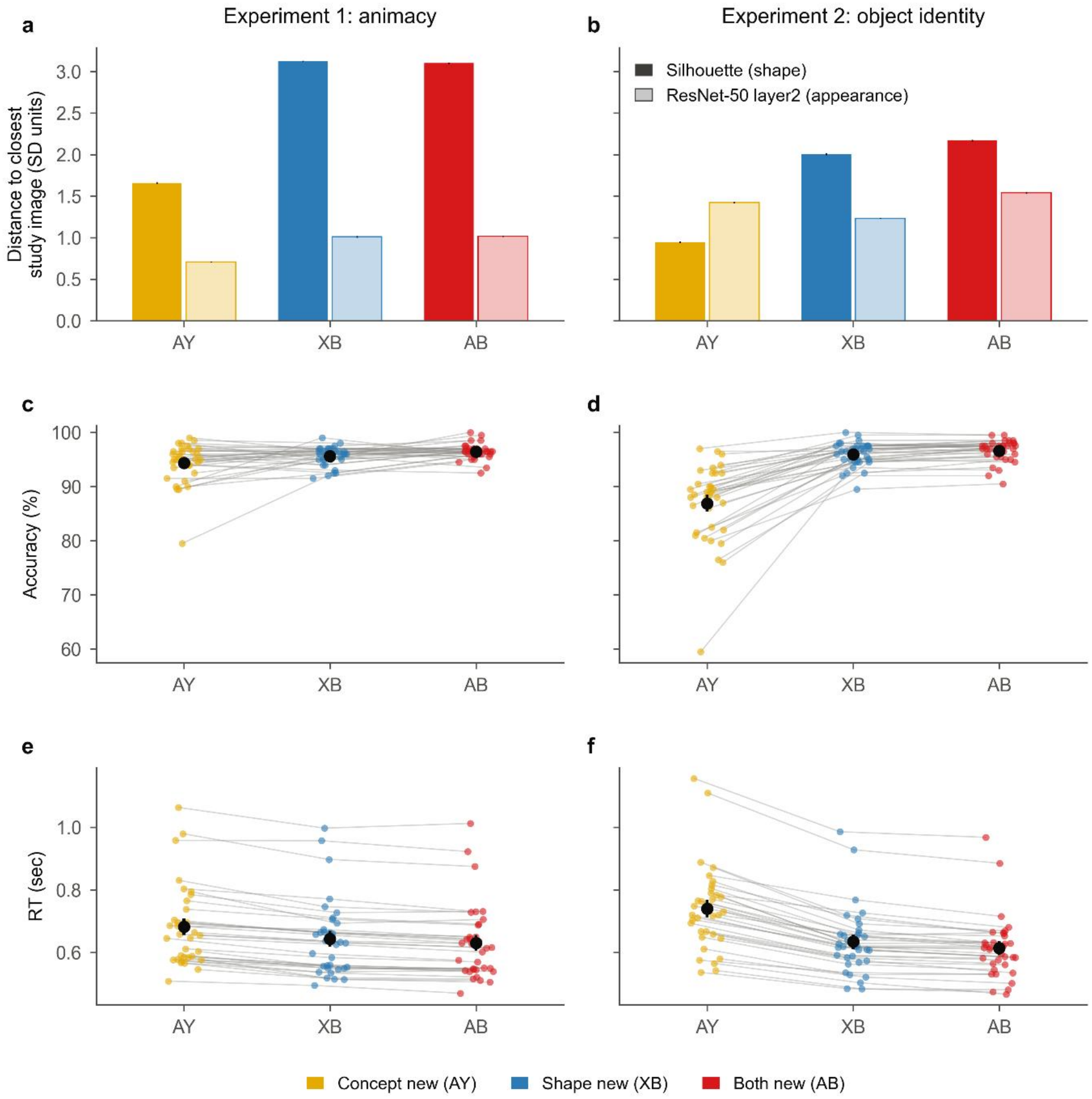
Stimulus structure and performance in the SFT task. a, b, Distance between the probe and the memorized image it resembled more closely in Experiment 1 (**a**; animacy, superordinate level) and Experiment 2 (**b**; object identity, basic level). Solid bars show the silhouette distance, which indexes shape, and light bars the cosine distance between ResNet-50 layer2 representations, which indexes overall appearance. Layer2 is an intermediate layer that captures visual features but carries less category information than the final layers. Each distance was taken to the more similar memorized image, because detecting a probe as new depends mainly on how much it differs from that image. Distances are expressed in units of the SD of the distances across all probe-to-memorized image pairs presented in the GRT task of the same experiment (Methods). **c-f**, Accuracy (**c, d**) and RT (**e, f**) in Experiment 1 (**c, e**) and Experiment 2 (**d, f**). Coloured points show individual participants, and grey lines connect the values of the same participant across conditions. In all panels, bars and black points show the mean across participants (n = 34 per experiment), and error bars show ±1 SE across participants. Distances and RTs were computed from the trials entering the SFT analysis, and accuracy from all formal trials (Methods). Colours indicate which dimension of the probe was new relative to the memorized images: the conceptual dimension only (AY, yellow), the perceptual dimension only (XB, blue), or both dimensions (AB, red). XY probes, which were identical to one of the memorized images, are not shown.

Accuracy was high for XB and AB probes at both levels (95.6% to 96.6%) and lower for AY probes, particularly at the basic level (94.4% and 86.9% in Experiments 1 and 2, Holm-adjusted *p*s ≤ 0.030; Fig. 2c, d). Correct responses were slowest for AY probes (0.683 and 0.740 sec), intermediate for XB probes (0.644 and 0.635 sec) and fastest for AB probes (0.630 and 0.614 sec; Holm-adjusted *p*s < 0.001; Fig. 2e, f; Supplementary Table 2).

#### Resilience capacity: Limited in all participants at the superordinate level but varied at the basic level

Shorter mean RTs for AB probes than for AY and XB probes (Fig. 2e, f) do not reveal whether the relationship between the two dimensions was facilitatory or inhibitory. Even if processing of each dimension were unaffected by the other, AB probes would be detected faster, because a “new” response could be made as soon as either dimension signalled novelty. To distinguish between these possibilities, we assessed resilience capacity, which compares observed performance in redundant-dimension condition (AB) with the performance predicted from the two single-dimension conditions (AY and XB) by the unlimited-capacity, independent, parallel (UCIP) model. A difference from the memorized images in either dimension was sufficient for a “new” response, giving an OR stopping rule. Under the UCIP model, the resilience function *R(t)* equals 1. *R(t)*<1 indicates limited capacity, meaning that the benefit of a probe differing in both dimensions is smaller than predicted. *R(t)*>1 indicates super capacity, meaning that this benefit exceeds the prediction. The standardized statistic *R_z_* is negative for limited capacity and positive for super capacity.

In the group analysis, participants showed significantly limited capacity at both the superordinate level (animacy, Experiment 1; *R_z_* =-28.718, *p* < 0.001; Fig. 3a) and the basic level (object identity, Experiment 2; *R_z_* =-9.89, *p* < 0.001; Fig. 3b). This limited capacity was also found in individual participants at the superordinate level, where *R_z_* was significantly negative for all 34 participants. At the basic level, however, individual results varied more: 18 of 34 participants showed limited capacity, 14 did not differ significantly from the benchmark UCIP model, and 2 showed super capacity.

**Fig. 3.**
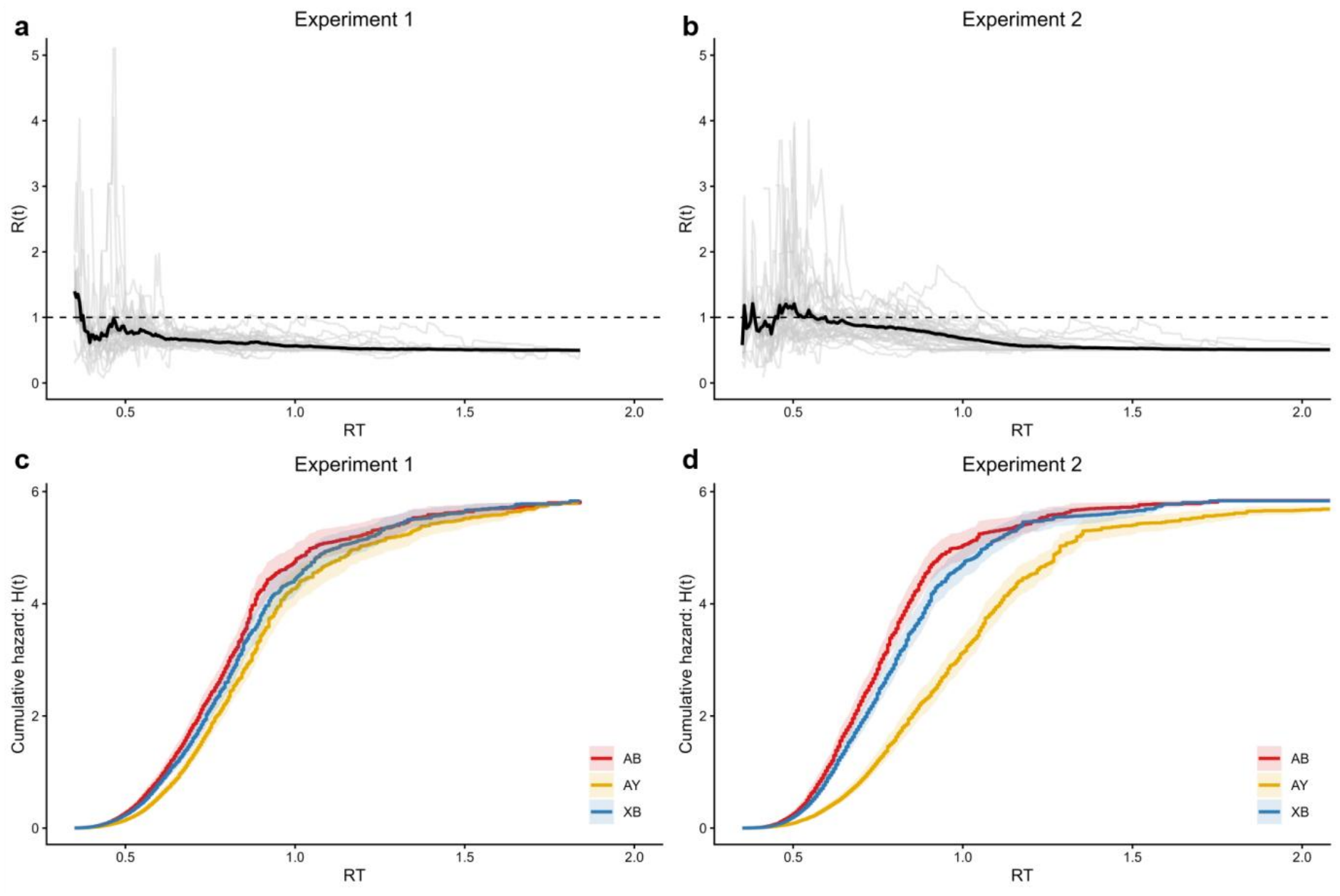
SFT measures of resilience capacity at the superordinate and basic levels. **a**, **b**, Resilience functions, *R(t)*, for Experiment 1 at the superordinate level and Experiment 2 at the basic level, respectively. Grey lines represent individual participants, the black line represents the group mean and the shaded region indicates ±1 SE across participants. The OR resilience function was calculated as 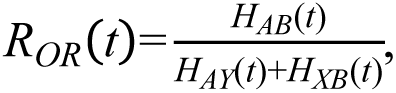 where *H(t)* denotes the cumulative hazard function of the correct RT distribution. The dashed horizontal line at *R(t)* = 1 represents the prediction of the UCIP model. Under this model, the two dimensions are processed in parallel and independently, and processing efficiency for either dimension is unaffected by the presence of the other. In the redundant-dimension condition (AB), the probe contained novelty signals on both dimensions, whereas in the single-dimension conditions (AY and XB), it contained a novelty signal on the conceptual or perceptual dimension only, respectively. Under the UCIP model, the cumulative hazard in AB is therefore predicted to equal the sum of the cumulative hazards in AY and XB, such that *H_AB_(t)* = *H_AY_(t)* + *H_XB_(t)* and *R(t)* = 1. *R(t)* < 1 indicates that the cumulative hazard in AB is smaller than predicted by the UCIP model, meaning that the benefit when both dimensions indicate that the probe is new is smaller than expected and processing shows limited capacity. *R(t)* > 1 indicates that the cumulative hazard in AB is larger than predicted, meaning that this benefit exceeds the UCIP prediction and processing shows super capacity. **c**, **d**, Group-mean cumulative hazard functions, *H*(t) =-ln *S(t)*, for the AB, AY and XB conditions in Experiment 1 and Experiment 2, respectively. Higher values of *H(t)* indicate faster responding. Shaded regions indicate ±1 SE across participants. Pairwise differences between the cumulative hazard functions were assessed using two-sided cluster-based sign-flipping permutation tests with 10000 permutations, with Holm correction applied within each experiment. Significant clusters were identified for all three pairwise comparisons in both experiments. In Experiment 1, *H_AB_(t)* exceeded *H_XB_(t)* from 0.509 to 0.808 sec and *H_AY_(t)* from 0.365 to 1.387 sec; *H_XB_(t)* exceeded *H_AY_(t)* from 0.375 to 0.953 sec, all Holm-adjusted *p*s = 0.0016. In Experiment 2, *H_AB_(t)* exceeded *H_XB_(t)* from 0.442 to 1.048 sec and again from 1.752 to 2.180 sec, Holm-adjusted *p*s = 0.0008 and 0.001, respectively. *H_AB_(t)* exceeded *H_AY_(t)* from 0.399 to 2.180 sec, and *H_XB_(t)* exceeded *H_AY_(t)* from 0.436 to 2.180 sec, both Holm-adjusted *p*s = 0.0008.

Comparisons of the cumulative hazard functions further showed that responses to AB probes were faster than to AY and XB probes within significant RT clusters at both conceptual levels (Holm-adjusted *p*s ≤ 0.0016; Fig. 3c, d). Notably, the difference between AB and AY covered a longer time window than between AB and XB, especially at the basic level. This benefit nevertheless remained below the UCIP prediction in the group analysis, consistent with inhibition between the two dimensions. Because perceptual novelty was detected faster, perceptual processing may have inhibited conceptual processing more than the reverse. Alternatively, perceptual processing may have dominated the competition for limited processing resources.

We then tested whether the limited capacity arose from the stimuli. AY probes were not identical to the memorized images in shape (Fig. 2a, b), so part of their novelty signal could have come from shape, speeding up AY responses and making capacity appear more limited than it was. For the same probe object, AY responses were indeed slightly faster when the shape distance was larger (1.9% and 2.7% shorter RTs per SD in Experiments 1 and 2; *p* = 0.005 and 0.023). However, capacity remained limited when *R_z_* was recomputed using only the AY trials with shape distances below the median for each probe object (Experiment 1, *R_z_* =-24.971, *p* < 0.001; Experiment 2, *R_z_* =-8.449, *p* < 0.001; Supplementary Note 1). Residual shape differences thus did not account for the limited capacity.

### GRT revealed that perceptual and conceptual dimensions interacted in both representation and decision, but in different ways between conceptual levels

We next asked whether and how the two dimensions interacted in representations and decisions, a question that SFT cannot answer. In the GRT task, participants judged whether a probe was congruent or incongruent with one of the memorized images on each dimension (Fig. 1c, d), producing four conditions: congruent on both dimensions (CC), on the perceptual dimension only (IC), on the conceptual dimension only (CI), or on neither (II).

#### Image distances, accuracy and RTs: Shape affected animacy judgements, whereas identity affected shape judgements

As in the SFT task, we measured the distance between the probe and the memorized image in shape and in overall appearance (Fig. 4a, b; Supplementary Table 1). CC probes, which were new but congruent with one of the memorized images on both dimensions, served as the reference for the other three conditions. The shape manipulation was again confirmed in both experiments. A conceptual change hardly affected appearance at the superordinate level, whereas at the basic level a change in object identity affected appearance more than a change in shape did..

**Fig. 4.**
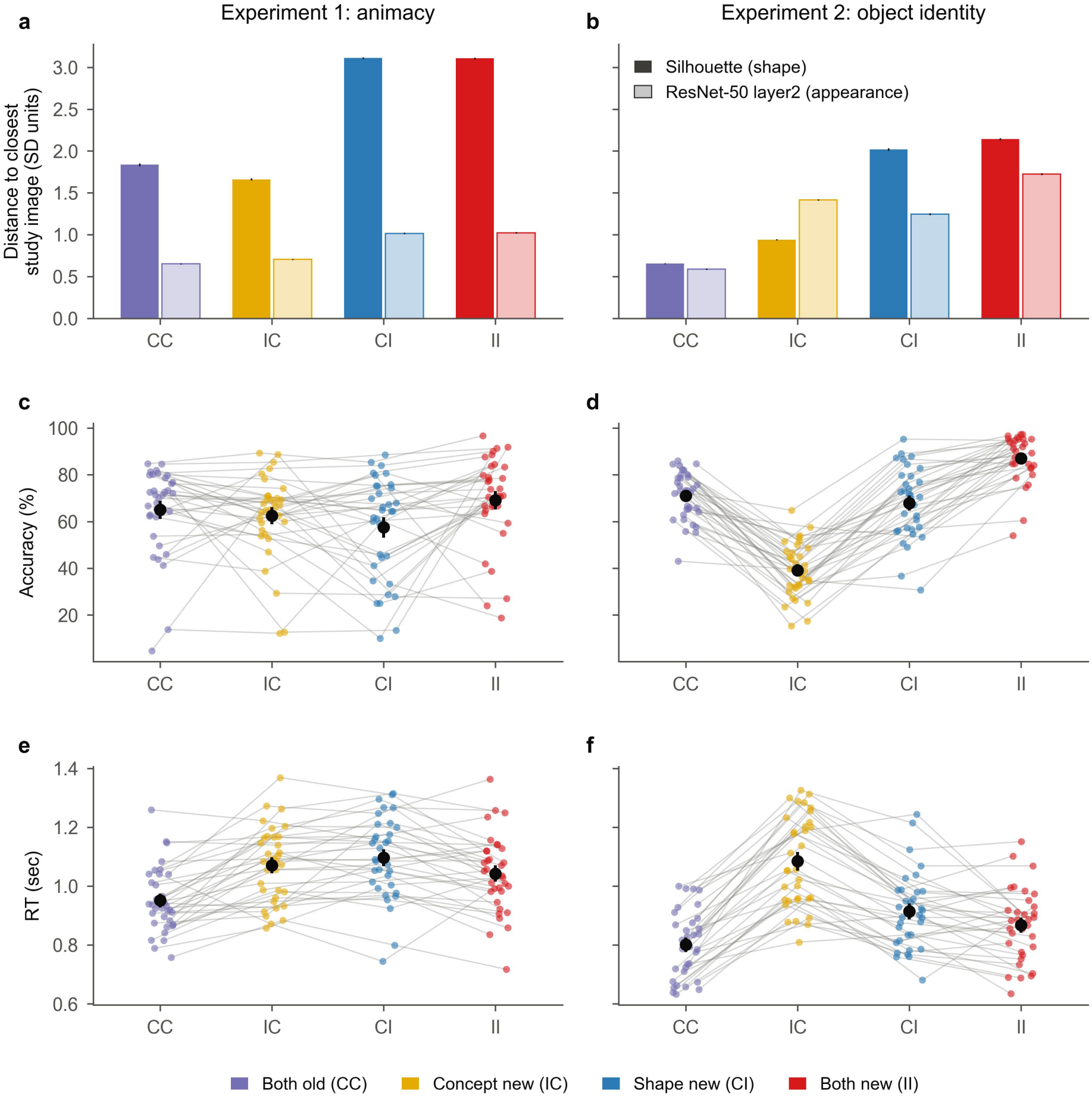
Stimulus structure and performance in the GRT task. a, b, Distance between the probe and the memorized image it resembled more closely in Experiment 1 (**a**; animacy, superordinate level) and Experiment 2 (**b**; object identity, basic level). Solid bars show the silhouette distance, which indexes shape, and light bars the cosine distance between ResNet-50 layer2 representations, which indexes overall appearance. Distances are expressed in units of the SD of the distances across all probe-to-memorized image pairs presented in the GRT task of the same experiment (Methods). **c-f,** Accuracy (**c, d**) and RT (**e, f**) in Experiment 1 (**c, e**) and Experiment 2 (**d, f**). Coloured points show individual participants, and grey lines connect the values of the same participant across conditions. In all panels, bars and black points show the mean across participants (n = 34 each), and error bars show ±1 SE across participants. Distances and accuracy were computed from all responded trials, and RTs from the correct ones, without RT trimming (Methods). Colours indicate on which dimension the probe was incongruent with the memorized images: neither (CC, purple), the conceptual dimension only (IC, yellow), the perceptual dimension only (CI, blue), or both dimensions (II, red).

At the superordinate level, accuracy did not differ significantly among the four conditions, *F*_(2.403, 79.289)_ = 2.555, *p* = 0.074, and responses were fastest for CC probes, Holm-adjusted *p*s ≤ 0.001. At the basic level, accuracy was lowest for IC and highest for II probes, and responses were slowest for IC and fastest for CC probes (Holm-adjusted *p*s ≤ 0.002; Fig. 4c-f; Supplementary Table 3). However, these differences also reflect how often participants chose each response. We therefore asked whether the judgement of one dimension changed when only the other dimension changed. For example, if the concept did not affect the shape judgement, participants should report a shape difference equally often for CC and IC probes, which differed only in concept.

At the superordinate level, a shape difference made participants report an animacy difference more often (CC vs CI: 15.9% vs 28.9%, *t*_(33)_ = 4.597, p < 0.001; IC vs II: 79.6% vs 90.6%, *t*_(33)_ = 4.917, p < 0.001), whereas an animacy difference did not affect reports of a shape difference (CC vs IC: 24.2% vs 27.4%, *t*_(33)_ = 1.042, *p* = 0.305; CI vs II: 75.3% vs 75.6%, *t*_(33)_ = 0.099, *p* = 0.922). At the basic level, an identity difference made participants report a shape difference more often (CC vs IC: 24.3% vs 45.7%, *t*_(33)_ = 11.908, *p* < 0.001; CI vs II: 79.1% vs 90.2%, *t*_(33)_ = 6.799, *p* < 0.001), whereas a shape difference increased response of an identity difference only when the identity also differed (IC vs II: 75.6% vs 95.0%, *t*_(33)_ = 11.465, *p* < 0.001; CC vs CI: 19.6% vs 19.4%, *t*_(33)_ =-0.127, *p* = 0.900). Thus, judgements of each dimension depended on the other, in different ways at the two levels.

To test whether a change on one dimension was simply easier to detect than a change on the other, we also computed discriminability (*d’)* for each dimension, using CC probes as the baseline. At the superordinate level, animacy changes were detected more accurately than shape changes (*d’* = 1.937 vs 1.498, *t*_(33)_ = 3.278, *p* = 0.002), whereas at the basic level, identity and shape changes were detected equally well (*d’* = 1.585 vs 1.591, *t*_(33)_ =-0.083, *p* = 0.934).

Because identity changes also affected overall appearance (Fig. 4b), we tested whether the influence of identity on shape reports arose from appearance differences other than shape. At matched appearance distances, CC probes were still reported as different in shape less often than IC probes (24.4% vs 45.7%, *t*_(33)_ = 11.021, *p* < 0.001), and CI probes less often than II probes (78.9% vs 90.0%, *t*_(33)_ = 6.667, *p* < 0.001; Supplementary Note 1). Thus, this influence was not explained by appearance differences.

#### Model comparisons: Interactions in representation and decision were present at both conceptual levels

These dependencies could arise in perception or in decisions. At the superordinate level, for example, a difference in shape may have increased the perceived difference in animacy, or biased participants’ decisions to judge the probes as different in animacy. Because both possibilities can produce the same response pattern, we used GRT-wIND to test whether the two dimensions interacted in perception, in decisions, or in both.

In GRT, each probe produces a perceptual representation on the two dimensions that varies from trial to trial, and participants respond by comparing this representation with decision bounds. If the two dimensions interact in perception, the representation of one dimension depends on the other, violating perceptual separability (PS), or the two dimensions vary together from trial to trial, violating perceptual independence (PI). If they interact in decisions, the decision bound for one dimension depends on the other, violating decisional separability (DS).

In both experiments, likelihood-ratio tests rejected every model that assumed PS, PI or DS (Experiment 1, all *p*s ≤ 0.007; Experiment 2, all *p*s < 0.001; for details see Table 1). Each dimension changed how the other was represented, the two dimensions were correlated within representations, and the decision bound for each dimension depended on the other. However, these tests do not reveal whether either direction of influence was stronger or whether the two dimensions received equal weight. We therefore examined selective attentional weighting first, followed by direction of influence within representations, and then direction of influence at the decision stage.

**Table 1.** Likelihood-ratio tests for perceptual separability (PS), perceptual independence (PI) and decisional separability (DS), Experiment 1 (superordinate level) and Experiment 2 (basic level).

| **Level** | **Test** | **Chi2** | **DF** | ***p*** | **Violation** |
|---|---|---|---|---|---|
| Superordinate | PS of Conceptual | 86.09 | 4 | <0.001 | YES |
|  | PS of Perceptual | 14.23 | 4 | 0.007 | YES |
|  | PI | 190.41 | 4 | <0.001 | YES |
|  | DS of Conceptual | 664.48 | 34 | <0.001 | YES |
|  | DS of Perceptual | 623.42 | 34 | <0.001 | YES |
| Basic | PS of Conceptual | 49.4 | 4 | <0.001 | YES |
|  | PS of Perceptual | 25.3 | 4 | <0.001 | YES |
|  | PI | 112.1 | 4 | <0.001 | YES |
|  | DS of Conceptual | 323.6 | 34 | <0.001 | YES |
|  | DS of Perceptual | 175.2 | 34 | <0.001 | YES |

***Note***. PS of Conceptual/Perceptual tests whether the perceptual representation of the conceptual (or perceptual) dimension remains unchanged across levels of the other dimension; rejection indicates a violation. PI tests whether perceptual variability along the two dimensions is statistically independent within a stimulus condition; rejection indicates a violation. DS of Conceptual/Perceptual tests whether the decision bound applied to the conceptual (or perceptual) dimension is independent of the value of the other dimension; rejection indicates a violation. All tests compared the full GRT-wIND model against the corresponding restricted model. Violation indicates whether the restricted model was rejected (YES) at the given significance level.

#### The relative weighting of perceptual and conceptual dimensions reversed across conceptual levels

To test whether the two dimensions received equal weight, we examined λ, a selective-attention parameter that GRT-wIND estimates for each participant. λ=0.5 indicates equal attentional weight, while λ>0.5 and λ<0.5 indicate more weight to the conceptual and perceptual dimensions, respectively. At the superordinate level, participants gave greater weight to shape than to animacy (λ = 0.421, *SD* = 0.215; *t*_(33)_ =-2.15, *p* = 0.039; Wilcoxon signed-rank test *V* = 176, *p* = 0.040). At the basic level, participants instead gave greater weight to object identity than to shape (λ = 0.582, *SD* = 0.114; *t*_(33)_ = 4.18, *p* < 0.001; *V* = 491, *p* < 0.001). Thus, selective attention favoured visual shape when participants distinguished broad categories but object identity when they distinguished specific objects.

#### Representations showed a visual-to-conceptual asymmetry at the superordinate level

We then asked which direction of influence was stronger in the representations. The visual-to-conceptual influence was measured as the shift in the conceptual dimension between probes differing only in shape, expressed as an absolute Cohen’s d (|*d*|) and averaged over conceptually congruent and incongruent probes. The conceptual-to-visual influence was measured in the same way.

At the superordinate level, shape influenced conceptual representations more strongly than the reverse (|*d*| = 1.133 vs 0.285; Fig. 5a). This difference was reliable by bootstrap, demonstrating an asymmetry favouring the visual shape (model-estimated difference = 0.848, 95% CI [0.630, 1.008]). At the basic level, the two influences were closer (|*d*| = 0.710 vs 0.616; Fig. 5b), and the difference was not reliable (model-estimated difference = 0.094, 95% CI [-0.046, 0.258]). However, the visual-to-conceptual influence was small when the probe matched one of the memorized images in object identity (|*d*| = 0.127) but large when it did not (|*d*| = 1.293), whereas the conceptual-to-visual influence was similar whether or not the probe matched in shape (|*d*| = 0.671 and 0.561, respectively).

**Fig. 5.**
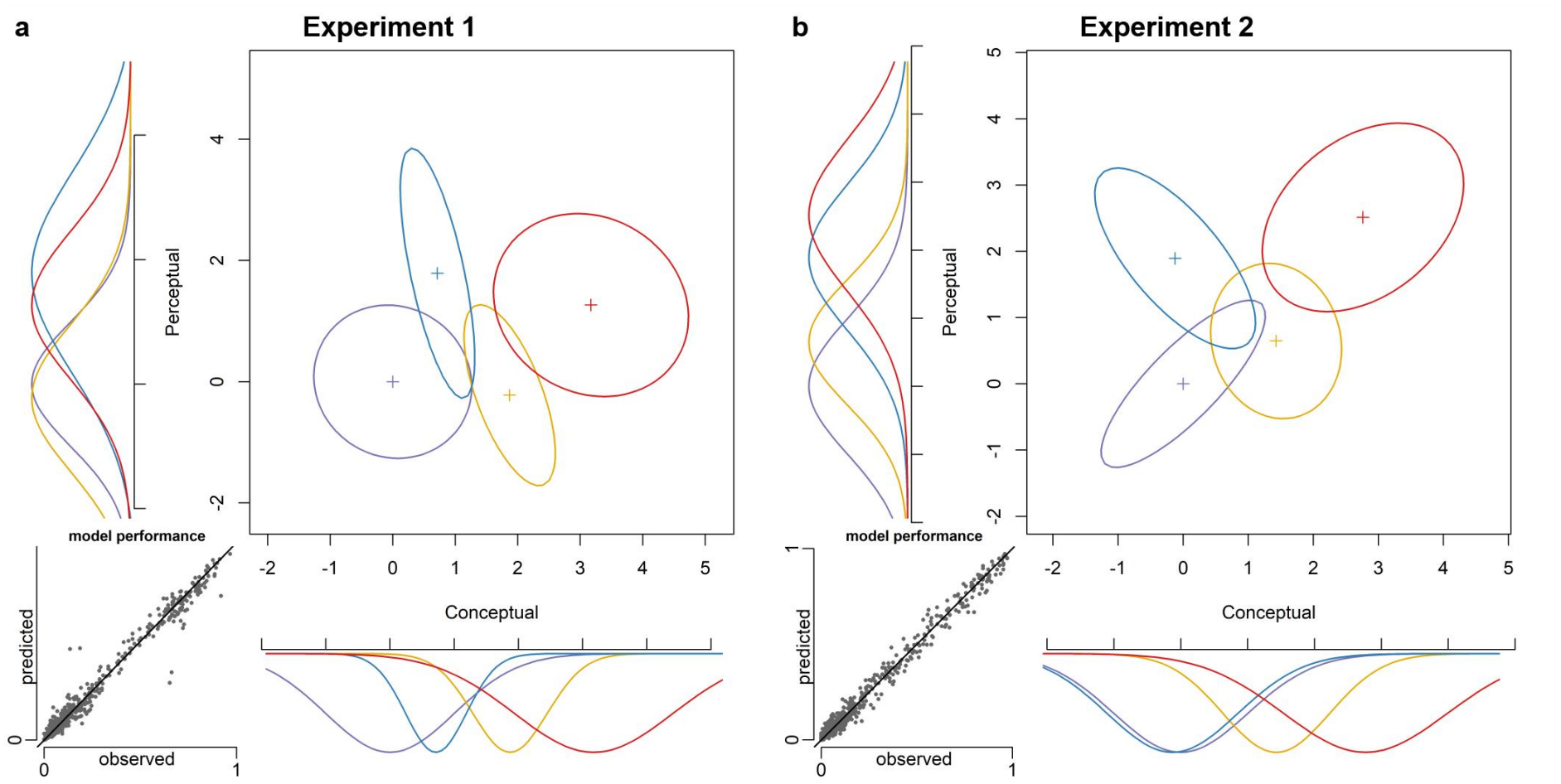
Representations of the perceptual and conceptual dimensions estimated by GRT-wIND. **a**, Fitted perceptual distributions for Experiment 1, in which the conceptual dimension was defined at the superordinate level by animacy. **b**, Fitted perceptual distributions for Experiment 2, in which the conceptual dimension was defined at the basic level by object identity. The horizontal and vertical axes represent positions along the conceptual and perceptual dimensions, respectively, in the fitted representational space. Purple, yellow, blue and red represent the CC, IC, CI and II conditions, respectively. Each ellipse represents a fitted bivariate Gaussian perceptual distribution, and plus signs mark the distribution means. The curves below and to the left of each main panel show the corresponding marginal distributions along the conceptual and perceptual dimensions. The visual-to-conceptual shifts reported in the text are the standardized horizontal separations between the CC and CI means and between the IC and II means. The conceptual-to-visual shifts are the standardized vertical separations between the CC and IC means and between the CI and II means. Differences in marginal location across levels of the other dimension indicate violations of perceptual separability, whereas tilted ellipses indicate correlations between the two dimensions and hence violations of perceptual independence. The lower-left insets compare observed response proportions with those predicted by the fitted model (R^2^ = 0.974 in a and 0.985 in b); the diagonal line represents perfect correspondence. CC = conceptually congruent and perceptually congruent; IC = conceptually incongruent and perceptually congruent; CI = conceptually congruent and perceptually incongruent; II = conceptually incongruent and perceptually incongruent.

#### The directional asymmetry at the decision stage was not detected

Finally, we asked which direction of influence was stronger in the decision bounds. For each participant, the visual-to-conceptual influence was measured as how much the decision bound for the conceptual dimension changed with the value on the perceptual dimension (the absolute slope of the bound, |b|). The conceptual-to-visual influence was measured in the same way.

At the superordinate level, the conceptual-to-visual influence was larger for 19 of 34 participants and on average (|b| = 0.321 vs 0.158), but the paired difference was not significant (*V* = 320, *p* = 0.70). At the basic level, the visual-to-conceptual influence was larger for 23 of 34 participants and on average (|b| = 0.249 vs 0.202), but again not significant (*V* = 402, *p* = 0.08). Thus, the numerically larger direction differed between the two conceptual levels, but neither showed a significant directional asymmetry in the group analysis.

### ResNet-50’s association with human performance reversed across the network hierarchy at the superordinate level

The analyses above characterize how humans combine perceptual and conceptual dimensions, but leave open whether this relationship changes across the hierarchy of visual processing. We therefore extracted representations of the probe and the two memorized images from successive layers of ResNet-50, an image-classification network whose layers range from simple visual features to more abstract, category-like features. For each GRT trial and each layer, we computed the cosine distance between the probe and each memorized image, and summarized the two distances by their minimum (the distance to the closer image), mean, and maximum. Distances were centred within each trial type, so that they captured differences between trials of the same type rather than differences between trial types. We then tested whether these distances predicted trial-level accuracy and RT (Supplementary Tables 4-5).

At the superordinate level, the direction of the association reversed across representational layers (Fig. 6a, b). From conv1 to layer3, greater distance predicted lower accuracy (4.0-7.6% lower odds of a correct response per SD increase in distance, Holm-adjusted *p* ≤ 0.043) and slower correct responses (about 1.1-1.7% longer RT per SD increase, all Holm-adjusted *p*s < 0.001). At layer4, greater distance instead predicted higher accuracy (6.0% and 6.3% higher odds for minimum and mean distance, Holm-adjusted *p* ≤ 0.002), and was not significantly associated with RT. This reversal in accuracy remained when an earlier-layer distance and the layer4 distance were entered into the same model (Supplementary Table 6).

**Fig. 6.**
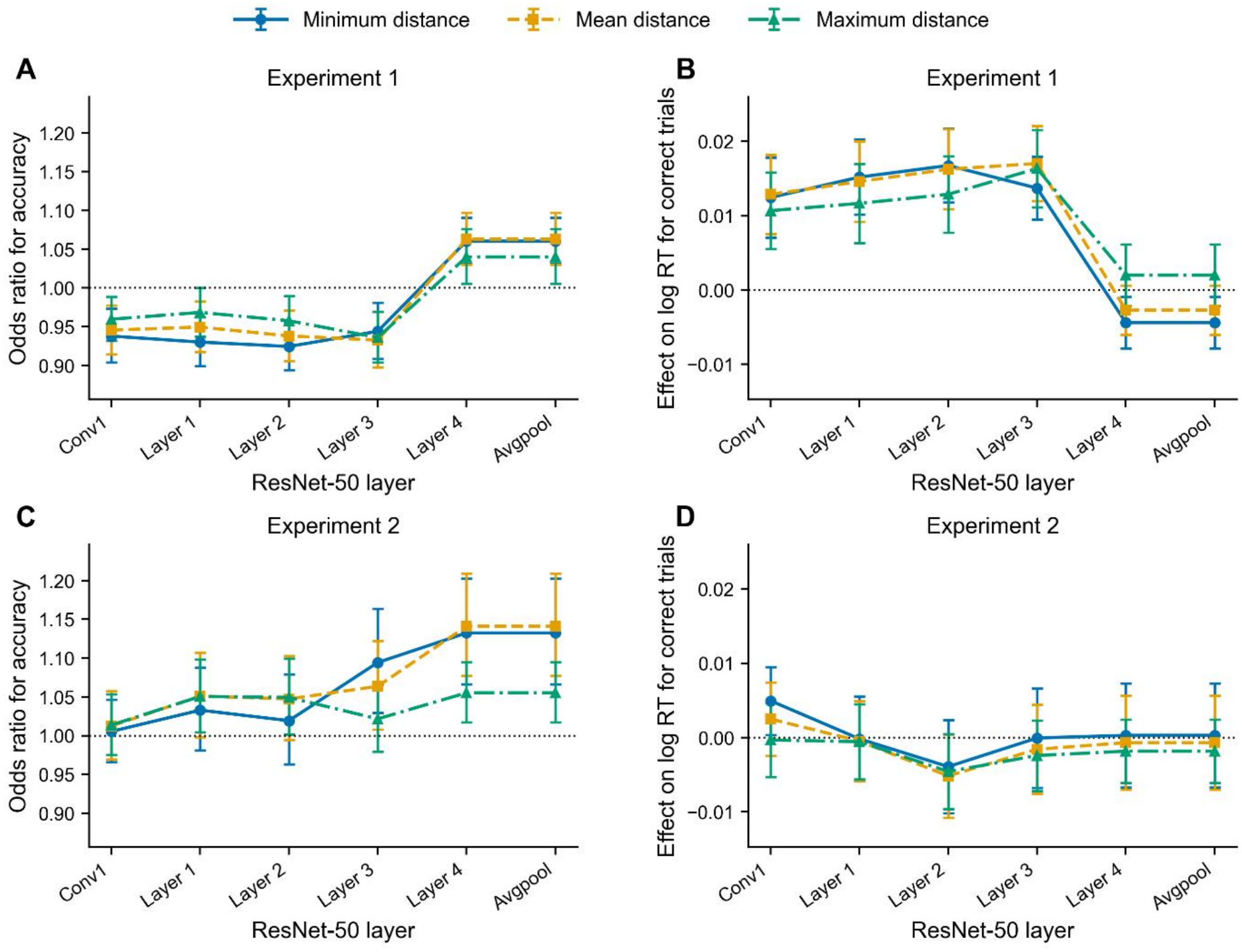
Associations between ResNet-50 representational distances and human recognition performance. **a**, **b**, Associations with accuracy and correct-response RT, respectively, in Experiment 1. **c**, **d**, Corresponding associations in Experiment 2. Points in a and c show odds ratios from binomial generalized estimating equations for accuracy; values below and above 1 indicate that greater distance predicted lower and higher odds of a correct response, respectively. Points in b and d show regression coefficients from linear models of log-transformed RTs on correct trials; positive and negative values indicate longer and shorter RTs, respectively. Blue circles, orange squares and green triangles denote the minimum, mean and maximum, respectively, of the two probe-to-memorized cosine distances. All models included GRT trial type. For both outcomes, missed responses were excluded before distance predictors were centred within trial type and standardized across all responded formal trials. Accuracy models were fitted to this full responded-trial sample, whereas RT models were subsequently restricted to correct responded trials with non-missing positive RTs; no latency cutoff was applied. Error bars show participant-clustered 95% confidence intervals, and horizontal dotted lines mark the null values of 1 for odds ratios and 0 for RT coefficients. Confidence intervals were not adjusted for multiplicity; inferential conclusions were based on Holm-adjusted *p* values reported in Supplementary Tables 4 and 5. Models were fitted separately for the two experiments. Each point was estimated from a separate model for the corresponding network stage and distance summary; connecting lines serve only as visual guides. Layer4 and avgpool yielded identical estimates because layer4 activation maps were reduced using the same global-average-pooling operation that defines avgpool.

At the basic level, the reversal was absent (Fig. 6c, d). Distances from conv1 to layer3 did not significantly predict accuracy (Holm-adjusted *p*s ≥ 0.055). At layer4, as at the superordinate level, greater distance predicted higher accuracy (13.3% and 14.1% higher odds of a correct response for minimum and mean distance, respectively, Holm-adjusted *p*s < 0.001). Distance was not significantly associated with RT in any layer (Holm-adjusted *p*s ≥ 0.613). Thus, layer4 distance predicted higher accuracy at both conceptual levels, whereas the opposite association in earlier layers, and hence the reversal, occurred only at the superordinate level. The same level-dependent pattern was found in two models trained differently from ResNet-50, a self-supervised model and a vision-language model (Supplementary Figs. 1, 2; Supplementary Tables 4-5).

## Discussion

Using two recognition tasks in which visual shape was crossed with animacy (superordinate level) or object identity (basic level), the present study revealed that perceptual and conceptual dimensions are processed interdependently, and that their relative weight shifts with how finely objects are categorized. At both conceptual levels, the two dimensions interacted in both representations and decisions, and the relationship appeared to be inhibitory rather than facilitatory. This integration was asymmetric, and the direction depended on the conceptual level, with the relative weighting of the two dimensions reversing between levels. ResNet-50 complemented this pattern: visual differences captured by the early and intermediate layers predicted poorer human performance only at the superordinate level. However, this result also indicates that a fixed, image-computable representation may not fully capture this flexibility.

Previous work showed that perceptual and conceptual dimensions each contribute to object memory and visual search ^3–5^ and interact in recognition-memory judgements ^9^. However, whether the two dimensions facilitate or inhibit each other has remained unclear. The limited capacity here suggests an inhibitory, rather than facilitatory, relationship between the processing of perceptual and conceptual dimensions. Limited capacity can arise from direct inhibitory interactions between the two dimensions ^22^, but also from limited processing resources or serial processing ^15^.

Neuroimaging studies have shown that visual shape and object category make distinguishable contributions to neural object representations ^23,24^. Category-related structure remains after measured visual dissimilarity is accounted for ^23^, and both shape and category contribute to representations in the dorsal and ventral visual pathways, while remaining closely associated throughout the visual hierarchy ^24^. Distinguishable neural contributions, however, do not show whether the two dimensions are processed independently in representations and decisions. The present GRT analyses addressed this gap directly: at both conceptual levels, the two dimensions interacted in both representations and decisions.

The direction and strength of this interaction varied across selective attention, representations and decisions, and differed between the two conceptual levels. Attentional weighting reversed across conceptual levels: visual shape was weighted more heavily at the superordinate level, and object identity at the basic level. At the superordinate level, this pattern extended to representations: visual shape influenced the conceptual dimension more strongly than the reverse. Although selective attention and representation converged here, they capture different components of processing: how much weight visual shape receives and how strongly it shifts the representation of the conceptual dimension. This shape dominance was not attributable to greater perceptual salience of shape changes, because in the GRT task, participants detected animacy changes more accurately than shape changes.

One possible account comes from the integrated visual-semantic model of Devereux et al. ^25^, in which shared, visually grounded semantic features supporting broad superordinate categories become active relatively early, whereas distinctive, object-specific information emerges more gradually. A related pattern appeared in a recent visual memory-search study ^5^: Visual similarity remained a significant predictor of performance after controlling for categorical and semantic similarity, whereas categorical and semantic similarity became much weaker predictors after controlling for visual similarity. This asymmetry suggests that some of the information captured by categorical and semantic similarity may be visually grounded.

A further explanation for this convergence is that superordinate-level categorization relies more on visual information than on semantic knowledge, so that an object can be classified as animate or inanimate without first being recognized. Evidence comes from texforms studies, which preserve coarse texture and form while making object identity unrecognizable. Texforms derived from animate and inanimate objects still elicit different patterns of activity across the ventral visual stream ^26^. Behaviourally, observers can classify texforms as animate or inanimate above chance, and a mixed-animacy visual-search advantage that depends on this classification emerges during early stages of processing rather than later, semantic ones ^27^. If animacy is partly conveyed by mid-level visual structure, the strong visual-to-conceptual influence observed here may reflect a shared visual basis for the two dimensions rather than weaker weighting of conceptual information itself.

At the basic level, by contrast, selective attention and representations dissociated: attentional weighting favoured object identity, whereas representations showed no significant directional asymmetry. This dissociation is not contradictory: conceptual identity can receive more attentional weight even when shape and identity influence each other’s representations equally. The absence of a significant representational asymmetry may reflect the close link between basic-level identity and visual structure, as members of a basic-level category typically share characteristic shapes and parts ^11,13^. In the present stimuli, identity changes also affected overall appearance, even more than shape changes did. This coupling is inherent to natural objects at the basic level and could only be avoided with artificial stimuli.

The greater weight on object identity was not attributable to greater perceptual salience of identity changes, because participants detected identity and shape changes equally well. It is broadly consistent with evidence that conceptual information becomes available first during memory retrieval, whereas perceptual information becomes available first during perception ^10^. Our task required participants to compare a probe with memorized images and thus involved a retrieval-like comparison, making a conceptual advantage compatible with this broader pattern. The two findings are not directly equivalent, however, because Linde-Domingo et al. ^10^ examined the timing of perceptual and conceptual processing rather than selective attention. Our results are also consistent with recent evidence that conceptual similarity is the main driver of recognition-memory judgements when targets and lures belong to the same concept ^9^, suggesting that conceptual dominance may be specific to fine-grained distinctions. An alternative explanation is that participants simply attended more to the dimension that varied more in the stimulus set. This might apply at the superordinate level, where there were four shape classes but only two animacy categories. At the basic level, however, shape varied at least as much as object identity (six regular shapes and more than twelve irregular shapes vs twelve identities), yet participants gave more weight to identity.

The close link between shape and identity at the basic level may also explain the RT pattern in the SFT task. At both conceptual levels, responses were slowest for probes with conceptual novelty only, and this disadvantage extended over a wider range of RTs at the basic level. Here, GRT estimates suggest a change in concept was easier to detect when the shape also differed than when it matched (|*d*| = 1.352 at the superordinate level and 1.293 at the basic level; Table 2), which may explain why probes with a novelty signal only on the conceptual dimension were slowest in both experiments. However, the levels differed for probes with the memorized concept. At the superordinate level, shape also shifted the perceived animacy of these probes (|*d*| = 0.914), so it affected probes with the memorized and a new animacy alike. At the basic level, shape hardly influenced probes with the memorized identity (|*d*| = 0.127), and mainly influenced those with a new identity. Distinguishing a new identity from the memorized one therefore depended largely on shape, so a new identity with a matching shape was particularly hard to detect.

**Table 2.** Condition-specific perceptual shifts estimated by GRT-wIND in Experiment 1 (superordinate level) and Experiment 2 (basic level).

| **Level** | **Effect** | **Contrast** | **Value** |
|---|---|---|---|
| Superordinate | Visual → Conceptual | CC vs CI, same conceptual level A1 | 0.914 |
|  |  | IC vs II, same conceptual level A2 | 1.352 |
|  | Conceptual → Visual | CC vs IC, same perceptual level B1 | 0.203 |
|  |  | CI vs II, same perceptual level B2 | 0.366 |
| Basic | Visual → Conceptual | CC vs CI, same conceptual level A1 | 0.127 |
|  |  | IC vs II, same conceptual level A2 | 1.293 |
|  | Conceptual → Visual | CC vs IC, same perceptual level B1 | 0.671 |
|  |  | CI vs II, same perceptual level B2 | 0.561 |

***Note***. Each value is the absolute standardized distance (\|*d*\|) between the means of two fitted perceptual distributions for probe types that differed on only one dimension, computed as the absolute difference between the two means divided by their pooled standard deviation. Visual → Conceptual values were measured along the conceptual dimension between probe types that differed only in visual shape; Conceptual → Visual values were measured along the visual dimension between probe types that differed only on the conceptual dimension. Condition labels indicate congruency with the memorized images on the conceptual dimension (first letter) and on the visual dimension (second letter): C, congruent; I, incongruent. The mean \|*d*\| for each direction reported in the main text is the average of the two values in that direction.

Although representations showed a directional asymmetry at the superordinate level, neither conceptual level showed a significant directional asymmetry at the decision stage. This does not mean that the two dimensions failed to interact in decisions: decisional separability was violated for both dimensions at both conceptual levels. Instead, participants differed in which direction was stronger, which may explain why the directional asymmetry in decisions was not significant.

The ResNet-50 analyses also showed that the association between visual differences and recognition depended on the conceptual level. At the superordinate level, greater distance between the probe and the memorized images in the early and intermediate layers predicted lower accuracy and slower correct RTs, consistent with a processing cost when the probe differed more from the memorized images in visual features. This cost parallels the GRT results at this level, where shape received more attentional weight and influenced the conceptual representation more strongly than the reverse. At the basic level, where object identity received more attentional weight, distances in these layers did not predict performance.

By contrast, greater distance in layer4, the deepest layer, predicted higher accuracy at both levels. This association was numerically stronger at the basic level (odds ratios of 1.133 and 1.141 vs 1.060 and 1.063), consistent with evidence that pretrained vision models depart most from human similarity judgements for coarse-grained relationships between concepts ^28^. Layer4 representations are more abstract and category-related ^29,30^, and animacy information emerges in the final layers of deep convolutional networks, including ResNet-50, independently of shape ^30^. Layer4 distance may therefore reflect conceptual information that humans used at both levels. Consistent with this possibility, at the basic level this benefit was weaker when the probe shared its identity with a memorized image than when it did not (Supplementary Table 7). Taken together, the results from all layers suggest that ResNet-50 captured information that humans used at both levels but, as a fixed, image-computable representation, may not fully capture how humans reweight visual information across conceptual levels.

This account, however, is based only on correlations between ANN distances and behaviour, which cannot show that humans and ANNs rely on the same computations. Moreover, conceptual level was varied between participants because some stimuli overlapped between the two experiments, so group differences cannot be fully ruled out. In addition, we examined visual shape together with animacy and basic-level identity. It remains to be tested whether the same pattern holds for other visual and conceptual properties and under more natural viewing conditions. Future studies could use EEG or MEG to test when the interaction between the two dimensions emerges, and whether it arises from feedforward processing of visual input or from feedback from conceptual knowledge.

In conclusion, object recognition does not evaluate perceptual and conceptual information independently. The two dimensions appear to be integrated through an inhibitory relationship. How they are integrated depends on the level of categorization. For superordinate distinctions, shape receives more attentional weight and influences the conceptual representation more strongly than the reverse. For basic-level distinctions, identity receives more attentional weight but remains tied to shape, so a new object with a familiar shape is harder to recognize as new. The ANN representations examined here captured this pattern only partially, a challenge for computational models of vision. Overall, these findings show that the relative contribution of perceptual and conceptual information to object recognition is not fixed, but depends on how finely objects are categorized.

## Methods

### Preregistration

The study was preregistered on the Open Science Framework on 25 June 2026. The preregistration is currently under embargo and will be made public upon acceptance. The preregistration, which described both experiments, was registered after data collection for Experiment 1 had been completed and before data collection for Experiment 2 began. Only Experiment 2 therefore constitutes a preregistered confirmatory test. Analyses of Experiment 1 followed the procedures described in the preregistration, but because the preregistration was written after these data had been collected, they do not constitute a confirmatory test and should be considered exploratory. The analyses of image distances, responses, and discriminability (*d’*), as well as the control analyses examining residual shape differences and appearance differences, were not preregistered. These analyses were added to describe the stimuli and rule out alternative explanations.

### Participants

Thirty-four adults were recruited for Experiment 1 through local university and community networks (18 women; *M* = 21.0 years, *SD* = 1.87, range from 19-25 years). The target sample size for each experiment was set a priori at 34 participants. This target provides 80% power to detect a medium within-participant effect (Cohen’s *d_z_* = 0.50) using a two-sided paired-samples t-test at *α* = 0.05, consistent with the sample-size rationale adopted by Romero Verdugo et al. ^31^ An independent sample of 34 adults was recruited for Experiment 2 through the same networks (20 women; *M* = 21.8 years, *SD* = 2.13, range from 19-27 years). No participants were excluded from either experiment. All participants reported normal or corrected-to-normal vision and provided written informed consent. Participants in the main experiments received CNY 30 per hour. The study was approved by the Ethics Committee of Liaoning University (NO. 2603PL0501).

### Apparatus

Both experiments were programmed in PsychoPy (v.2025.1.1) ^32^ and run on a computer connected to a 23.8-inch monitor with a refresh rate of 60 Hz and a resolution of 1920 × 1080 pixels. Participants were seated at an approximate viewing distance of 57 cm and were tested individually in a quiet laboratory equipped with a video-monitoring system.

### Stimuli

#### Experiment 1

The stimulus set comprised 64 greyscale photographs of isolated objects provided by Proklova et al. ^23^ Minor adjustments were made to a subset of the images to improve their correspondence with the intended visual-shape classes. Half of the images depicted animate objects and half depicted inanimate objects, defining the conceptual dimension (animacy). Within each animacy category, the objects were organized into four visual-shape classes: circle, semicircle, ellipse, and triangle. Each combination of animacy category and visual shape contained two basic-level object identities, each represented by four exemplars.

#### Experiment 2

Experiment 2 used 96 greyscale object images constructed to cross basic-level object identity with visual shape. Some of these images were adapted from Experiment 1, and the others were selected by the authors. The stimuli were organized into six groups. Each group contained two basic-level object identities, each represented in two visual-shape variants, with four exemplars of each identity-shape combination. The two object identities within each group belonged to the same superordinate category. The conceptual dimension was therefore defined by basic-level object identity rather than superordinate category, whereas the perceptual dimension was defined by visual shape. An independent stimulus-screening task confirmed that the two visual-shape variants of each object identity were consistently grouped by object identity rather than by visual shape (Supplementary Note 2 and Supplementary Table 8). All images were converted to greyscale and edited to standardize the background, image dimensions and approximate object size. Each image size in both experiments was 400 × 400 pixels. They were presented on a uniform grey background and subtended 4° × 4° of visual angle.

Minor adjustments were made where necessary to ensure that each image corresponded clearly to its intended visual-shape variant. Two objects, the snail and the boat, were modified to match their shape classes more closely. For both objects, some images were replaced with images obtained from the internet, which were cropped from their backgrounds and converted to greyscale, and some images were digitally edited. The new snail images had rounder shells, and the head of the snail was reduced in size, so that the snail matched the circle class more closely. Some of the boat images were flipped vertically, so that they were wider at the top and narrower at the bottom, as were the pinecones and owls in the same shape class. In this orientation, the boat images were closer in silhouette to the other objects in the class than when flipped back (mean distance 0.191 vs 0.209). The stimulus images are available with the data (see **Data availability**).

### Design and procedure

Both experiments used a 2 × 2 within-participant design crossing conceptual congruency (congruent vs incongruent) with perceptual congruency (congruent vs incongruent). Conceptual congruency indicated whether the probe matched the memorized objects on the conceptual dimension, whereas perceptual congruency indicated whether it matched them on the perceptual dimension, defined by visual shape.

In Experiment 1, the conceptual dimension was defined at the superordinate level by animacy; in Experiment 2, it was defined at the basic level by object identity. The factorial combination of the two dimensions produced four conditions: conceptually congruent and perceptually congruent (CC), conceptually incongruent and perceptually congruent (IC), conceptually congruent and perceptually incongruent (CI), and conceptually incongruent and perceptually incongruent (II).

Each experiment comprised two tasks: a four-choice matching task analysed using GRT, and a search-for-new task analysed using SFT, each described in turn below. All participants completed the GRT task before the SFT task. A varied-mapping procedure was used in both tasks, such that each image could serve as a memorized item on some trials and as a probe on others. Before each formal task, participants completed a practice block (16 trials in the GRT task and 6 trials in the SFT task) with trial-by-trial feedback indicating whether each response was correct, incorrect or missed. For the GRT task, participants proceeded to the formal task after achieving at least 40% accuracy and no more than one missed response within a practice block. No feedback was provided during the formal tasks. Trial order was randomized within each block, and participants were allowed a self-paced break after each block. The complete trial sequences, presentation timings and response mappings for both tasks are shown in Fig. 1. The same response mappings were used for all participants.

#### Four-choice visual short-term memory matching task (i.e., GRT task)

On each trial, participants first memorized two images. A probe image was then presented, and participants classified it according to whether it was congruent or incongruent with the memorized images on the conceptual and perceptual dimensions. The formal task comprised ten blocks of 60 trials without feedback. Each condition was presented 150 times, yielding 600 experimental trials in total.

#### Search-for-new visual short-term memory task (i.e., SFT task)

On each trial, participants memorized two images. Following a retention interval, a probe image was presented, and participants judged whether it was new (i.e., not identical to either memorized image) or old.

The three new-probe conditions were labelled according to the notation introduced by Little et al. ^16^: AY indicated that the probe contained a novelty signal on the conceptual dimension only, XB indicated that it contained a novelty signal on the perceptual dimension only, and AB indicated that it contained novelty signals on both dimensions. AY and XB were the single-dimension conditions, and AB was the redundant-dimension condition. In the XY condition, the probe was identical to one of the memorized images and therefore required an old response. The AY, XB and AB conditions each contained 200 trials, and the XY condition contained 600 trials, yielding equal numbers of new- and old-probe trials. The 1200 formal trials were divided into 20 blocks of 60 trials.

Testing was completed within three consecutive days. Participants completed the GRT task on the first day. Because the SFT task lasted slightly more than 2 hours, it was divided into two sessions to reduce fatigue. Depending on scheduling availability, the two sessions were completed either in the morning and afternoon of the second day or in the afternoon of the second day and the morning of the third day.

### Data analyses

Although participants completed the GRT task before the SFT task, the analyses are presented in the order of the study hypotheses. We first used SFT to assess resilience capacity when the conceptual and perceptual dimensions jointly contributed to recognition, and then used GRT to test for interactions between the two dimensions in representation and decision. Finally, computational analyses tested whether distances in pretrained ANN representational spaces predicted trial-level human performance.

#### Image distances

To check whether the conceptual and perceptual dimensions varied independently in the stimuli, we computed the distance between the probe and each of the two memorized images. Shape distance was computed from object silhouettes (Supplementary Fig. 3). The silhouette of each image was defined as the non-transparent region, with holes filled. After the centroids of the two silhouettes were aligned, distance was calculated as 1 minus the intersection over union (i.e., the area shared by the two silhouettes divided by the area covered by either), so that 0 indicates identical silhouettes and 1 no overlap. Appearance distance was the cosine distance between the ResNet-50 layer2 representations of the two images (see *Computational representational analyses*). Layer2 was chosen because it is an intermediate layer that captures visual features but carries less category information than the final layers ^30^.

For each trial, each distance was taken to the more similar of the two memorized images, because detecting a probe as new depends mainly on how much it differs from that image. Distances were expressed in units of the SD of the distances across all probe-to-memorized image pairs presented in the formal GRT trials of the same experiment, so that the measures and the two experiments were on a common scale. Condition means were computed for each participant from the trials entering the corresponding analysis and then averaged across participants: responded trials in the GRT task, and correct trials retained after RT trimming in the AY, XB and AB conditions of the SFT task.

As robustness checks, shape distance was also computed without filling holes and after rescaling the two silhouettes to the same longer side, and appearance distance was also computed from ResNet-50 layer1 and layer3 and from the patch-mean representation of DINOv2 (Data availability).

### Systems factorial technology

#### Behavioural analyses and resilience capacity

The same SFT analysis procedure was applied separately to the two experiments. Practice trials were excluded. RT analyses included correct trials only. Within each participant and condition, correct trials with RTs more than three SDs from the corresponding mean were excluded. This procedure excluded 524 trials (1.34% of correct trials) in Experiment 1 and 526 trials (1.37%) in Experiment 2. Accuracy was computed from all formal trials, with missed responses and the trials excluded by this procedure counted as errors. Mean RT was computed from the correct trials retained after this procedure. Accuracy and mean RT were compared among AY, XB and AB probes using repeated-measures ANOVAs with Greenhouse-Geisser correction, followed by paired t-tests with Holm correction (Supplementary Table 2).

How conceptual and perceptual dimensions were combined (i.e., processing efficiency) was assessed using the OR resilience function, because the AY and XB conditions each contained a target feature on one dimension (i.e., new) and a distractor feature on the other (i.e., old). For each condition, the survivor function was defined as *S(t)* = *P*(T > *t*), and the corresponding cumulative hazard function was *H*(t) =-ln *S(t)*. The OR resilience function was calculated as

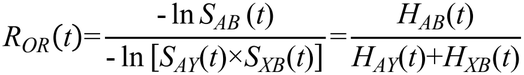

Under the UCIP model with an OR stopping rule, *R_OR_(t)* = 1. *R_OR_(t)* < 1 indicates limited capacity, whereas *R_OR_(t)* > 1 indicates super capacity.

For each participant, the overall standardized resilience statistic, *R_z_*, was obtained using ucip.test in the sft R package ^33^, with the complete correct-RT distributions from the AB, AY and XB conditions and an OR stopping rule. A significant negative *R_z_* indicated limited capacity, a significant positive *R_z_* indicated super capacity, and a non-significant value indicated performance consistent with the UCIP model. Individual statistics were combined at the group level using Stouffer’s method:

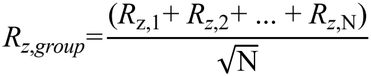

To compare the time courses of the three target-present conditions, cumulative hazard functions *H(t)* were estimated separately for each participant over a common time grid. Pairwise differences between the AB, AY and XB conditions were assessed using two-sided cluster-based sign-flipping permutation tests with 10000 permutations and a cluster-forming threshold of *p* < 0.05. Cluster-level probabilities were adjusted using Holm’s procedure.

#### Control analyses for residual shape differences

AY probes were not identical in shape to the memorized images, so we tested whether this residual shape difference contributed to the limited capacity. First, we tested whether AY responses were faster when the shape distance was larger. The log RT of the AY trials retained after trimming was regressed on the shape distance between the probe and the more similar memorized image, with participant and probe object as fixed effects and standard errors clustered by participant. Because probe object was a fixed effect, the estimate reflects only differences in shape distance among trials with the same probe object.

Second, we recomputed *R_z_* after removing the AY trials with larger shape distances. For each probe object, the retained AY trials were split at the median shape distance, so that the two halves contained similar numbers of trials and the same probe objects. *R_z_* was then recomputed using only the AY trials below the median, in which the shape of the probe matched the memorized images more closely, together with all retained XB and AB trials. If the residual shape difference accounted for the limited capacity, capacity should no longer be limited in these trials.

### General recognition theory

#### Behavioural analyses

Accuracy was computed from all trials with a response, and RT from correct trials without trimming. To test whether one dimension affected reports on the other, we computed, for each participant, the percentage of trials on which a difference was reported on each dimension (shape: CI or II responses; concept: IC or II responses). These percentages were compared between probes that differed only on the other dimension, using paired *t*-tests (shape reports: CC vs IC and CI vs II; concept reports: CC vs CI and IC vs II). Accuracy and mean RT were compared among CC, IC, CI and II probes in the same way (Supplementary Table 3).

#### Control analyses

To test whether the effect of concept on shape reports reflected differences in appearance, the comparisons of shape reports were repeated with appearance distances matched. Trials were grouped by appearance distance into intervals of 0.25 SD, and only intervals with at least 100 trials in each of the two conditions were used. For each participant, the percentage of shape reports in each condition was computed within each interval and then averaged across intervals, so that the two conditions were compared at matched appearance distances. To compare how well changes on the two dimensions were detected, we computed *d’* for each dimension. Hits were reports of a difference on a dimension when the probe differed only on that dimension (shape: CI probes; concept: IC probes), and false alarms were the same reports for CC probes. Rates were computed with the log-linear correction, and *d’* was compared between dimensions using a paired *t*-test.

#### GRT-wIND

The same GRT analysis procedure was applied separately to the two experiments. Practice trials were excluded, and each participant’s responses were organized into a 4 × 4 confusion matrix representing the four trial types and four response alternatives. The conceptual dimension was designated dimension A and the perceptual dimension B.

A group-level GRT-wIND model was fitted to the individual confusion matrices using the grtools package in R ^34^. The full model was fitted from multiple randomized starting points, and the converged solution with the lowest negative log-likelihood was retained.

Likelihood-ratio tests compared the full model with restricted models imposing perceptual separability for each dimension, perceptual independence, or decisional separability for each dimension. Perceptual separability (PS) holds when the perceptual representation of one dimension remains unchanged across the levels of the other dimension. Perceptual independence (PI) holds when perceptual variability along the two dimensions is statistically independent within a stimulus condition. Decisional separability (DS) holds when the decision bound applied to one dimension does not depend on the value of the other dimension. Rejection of a restricted model therefore indicated a violation of the corresponding assumption.

To characterize the direction of perceptual coupling, we quantified changes in the representation of each dimension across the two levels of the other dimension. For each comparison, the absolute difference between the corresponding fitted perceptual means was divided by the pooled SD of the two fitted perceptual distributions, 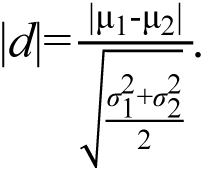 This yielded a model-derived absolute Cohen’s *d* for each perceptual shift. The two visual-to-conceptual shifts and the two conceptual-to-visual shifts were then averaged separately, producing a mean |d| for each direction. The directional contrast was defined as the mean visual-to-conceptual shift minus the mean conceptual-to-visual shift, and its uncertainty was estimated using a bootstrap 95% confidence interval. Conventional values of 0.20, 0.50 and 0.80 were used only as descriptive reference points for small, medium and large shifts, respectively ^35^.

The participant-specific parameter λ was treated separately as an index of selective attention, indexing the relative weight assigned to each dimension. λ = 0.5 indicates equal weighting, λ > 0.5 indicates greater weighting of the conceptual dimension, and λ < 0.5 indicates greater weighting of the perceptual dimension. Within each experiment, λ was compared with the equal-weighting value of 0.5 using a one-sample t-test, with a Wilcoxon signed-rank test used as a non-parametric robustness check.

Directional decisional coupling was quantified from the absolute slopes of the participant-specific decision bounds (|b|). The absolute value of b_y1_ indexed the influence of the perceptual dimension on decisions along the conceptual dimension, whereas the absolute value of b_x2_ indexed the influence of the conceptual dimension on decisions along the perceptual dimension. The two effects were compared within participants using a paired Wilcoxon signed-rank test.

### Computational representational analyses

Computational representational analyses were conducted separately for the two experiments to test whether the relationship between ANN-derived distance and trial-level performance in the GRT task changed across successive layers of the network. The primary analyses focused on ResNet-50, a supervised convolutional neural network whose successive layers provide a representational hierarchy from relatively local visual features to more abstract object representations. ResNet-50 was used as a fixed feature extractor, with its pretrained parameters unchanged. No model parameters were updated using the experimental stimuli or behavioural data. Because the conceptual dimension differed between experiments, all models were fitted separately within each experiment.

Representations were extracted from conv1, layer1, layer2, layer3, layer4 and avgpool. Spatial activation maps from conv1 through layer4 were reduced to one feature vector per image using global average pooling. Because avgpool applies the same operation to the layer4 activation maps, layer4 and avgpool yielded identical feature vectors and hence identical distances. Greyscale stimuli were converted to three-channel images and processed using the pretrained ResNet-50 preprocessing pipeline.

For each GRT trial, cosine distance was calculated between the probe representation and the representation of each of the two memorized images. The two probe-to-memorized distances were summarized by their minimum, mean, and maximum. The minimum indexed the closest probe-to-memorized match, the mean indexed average dissimilarity to the two memorized images, and the maximum indexed the larger of the two probe-to-memorized distances.

Within each experiment, missed responses were excluded before centring and standardization. For each ANN representation and distance summary, distances were centred within GRT trial type by subtracting the corresponding mean among responded formal trials of that type. The centred values were then standardized across all responded formal trials, and the same standardized predictors were used in the accuracy and RT analyses. A one-unit increase therefore represented a one-SD increase in trial-type-centred distance, with the SD calculated across all responded formal trials. Trial type was retained as a categorical predictor in every model to account for baseline differences among the four experimental conditions, with CC as the reference level.

Both accuracy and RT models included trial type and one standardized ANN-derived distance measure. Accuracy analyses included all responded formal trials and used binomial generalized estimating equations with participant as the clustering variable, an independence working correlation, and robust covariance estimates. After preprocessing and standardization, RT analyses were restricted to correct responded formal trials with non-missing positive RTs. No latency cutoff was applied. RTs were log-transformed and analysed using ordinary least-squares linear models with participant-clustered robust standard errors. Separate single-predictor models were fitted for each ANN representation and each minimum, mean, and maximum distance summary. Within each experiment and model family, Holm correction was applied separately for accuracy and RT across all focal ANN-distance coefficients from the corresponding representation × distance-summary combinations. Intercept and trial-type coefficients were not included in the correction. Confidence intervals were based on participant-robust covariance estimates.

Because distances from different ResNet-50 layers could share trial-level variation, targeted joint models tested whether earlier-layer and layer4 distances retained separable associations with behaviour when considered simultaneously. Each joint model included trial type, one distance summary from conv1, layer1, layer2, or layer3, and the corresponding layer4 distance summary. Each distance coefficient was therefore estimated after accounting for the other distance predictor. These models tested whether the opposing association directions persisted after mutual adjustment; they did not test whether the two coefficients differed from one another. The same preprocessing, trial-inclusion criteria, and accuracy and RT model specifications were used as in the single-predictor analyses. Holm correction was applied separately for each outcome across the two distance coefficients from all 12 joint models, yielding 24 focal coefficients for accuracy and 24 for RT (Experiment 1, Supplementary Table 6; Experiment 2, Data availability).

To test whether the association between distance and performance differed among trial types, we fitted models in which the distance slope could vary with the conceptual and perceptual match between the probe and the memorized images: accuracy (or log RT) ∼ trial type + distance + distance × conceptual match + distance × perceptual match + distance × conceptual match × perceptual match. Conceptual match and perceptual match were coded +0.5 (same) and -0.5 (different). These models were fitted for each ResNet-50 layer and distance summary (15 models per outcome), with the same trial-inclusion criteria, standardization and model specifications as in the single-predictor analyses. A joint Wald test of the three interaction terms (χ², 3 df) assessed whether the distance slope differed across the four trial types. Holm correction was applied separately for accuracy and RT across the 15 models, for each trial type (trial-type-specific slopes) and for each interaction term. Holm correction was applied separately for accuracy and RT across the 15 models, for each trial type and for each interaction term (Experiment 2 interaction terms, Supplementary Table 7; all other estimates are available with the data).

To test whether the results were specific to ResNet-50, the single-predictor analyses were repeated with two models trained differently: DINOv2 (ViT-B/14), a self-supervised model, and Chinese-CLIP (ViT-B/16), a vision-language model. Distances were computed from the patch-mean and CLS-token representations of DINOv2 and from the image and text representations of Chinese-CLIP, and Holm correction was applied within each model (Supplementary Figs. 1, 2; Supplementary Tables 4-5).

## Data and code availability

All the anonymized behavioural data, custom code, statistical estimates not included in the Supplementary Information, and figures will be available at https://github.com/shangll/OData_AsymRecog.

## Use of large language models

As none of the authors is a native English speaker, we used ChatGPT (OpenAI) and Claude (Anthropic) to improve the language of the manuscript. We also used Claude to help revise parts of the analysis code. We checked all text and code and take full responsibility for the content of this article.

## Acknowledgement

We thank Marius Peelen for his constructive and insightful comments and for his suggestions on the analyses, in particular on quantifying the perceptual similarity of the stimuli. His feedback substantially improved the manuscript.

## CRediT Author Statement

Linlin Shang: Writing, Methodology, Conceptualization, Investigation, Data analysis, Funding acquisition. Lu-Chun Yeh: Writing - review & editing, Methodology, Conceptualization. Cheng-Ta Yang: Writing - review & editing, Methodology.

