## Supplementary Information for "Asymmetric Integration of Perceptual and Conceptual Dimensions in Visual Object Recognition"

**Supplementary Table 1.** Distance between the probe and the more similar memorized image in each condition (SD units).

| | | **Experiment 1** | | **Experiment 2** | |
|---|---|---|---|---|---|
| **Task** | **Condition** | **Shape** | **Appearance** | **Shape** | **Appearance** |
| SFT | AY | 1.659 | 0.708 | 0.947 | 1.425 |
| | XB | 3.125 | 1.011 | 2.007 | 1.233 |
| | AB | 3.103 | 1.017 | 2.168 | 1.542 |
| GRT | CC | 1.837 | 0.651 | 0.655 | 0.587 |
| | IC | 1.662 | 0.704 | 0.939 | 1.416 |
| | CI | 3.111 | 1.015 | 2.020 | 1.246 |
| | II | 3.108 | 1.022 | 2.142 | 1.724 |

***Note.*** Shape distance is the silhouette distance and appearance distance is the cosine distance between ResNet-50 layer2 representations. Each distance was taken to the more similar of the two memorized images, averaged across participants, and expressed in units of the SD of the distances across all probe-to-memorized image pairs presented in the GRT task of the same experiment. Experiment 1, superordinate level (animacy); Experiment 2, basic level (object identity). AY, conceptual dimension new; XB, perceptual dimension new; AB, both new. CC, congruent on both dimensions; IC, conceptually incongruent; CI, perceptually incongruent; II, incongruent on both.

**Supplementary Table 2.** Comparisons of accuracy and mean RT among AY, XB and AB probes in the SFT task

**a, Repeated-measures ANOVAs**

| **Experiment** | **Measure** | **AY** | **XB** | **AB** | $F$ | **df** | $p$ | $\eta p^2$ |
|---|---|---|---|---|---|---|---|---|
| 1 | Accuracy (%) | 94.4 (3.7) | 95.6 (1.8) | 96.5 (1.5) | 8.754 | 1.446, 47.712 | 0.002 | 0.210 |
| | RT (sec) | 0.683 (0.129) | 0.644 (0.122) | 0.630 (0.121) | 148.959 | 1.518, 50.108 | < 0.001 | 0.819 |
| 2 | Accuracy (%) | 86.9 (7.4) | 95.9 (2.2) | 96.6 (2.0) | 75.132 | 1.032, 34.049 | < 0.001 | 0.695 |
| | RT (sec) | 0.740 (0.135) | 0.635 (0.106) | 0.614 (0.100) | 223.188 | 1.202, 39.672 | < 0.001 | 0.871 |

**b, Paired comparisons**

| **Experiment** | **Measure** | **Comparison** | **Mean difference** | $t_{(33)}$ | **Holm-adjusted** $p$ | **Cohen’s** $d$ |
|---|---|---|---|---|---|---|
| 1 | Accuracy | AY - XB | -1.3 | -2.266 | 0.030 | -0.389 |

| **Experiment** | **Measure** | **Comparison** | **Mean difference** | $\boldsymbol{t_{(33)}}$ | **Holm-adjusted** $\boldsymbol{p}$ | **Cohen’s** $\boldsymbol{d}$ |
|---|---|---|---|---|---|---|
| | (%) | AY - AB | -2.1 | -3.520 | 0.004 | -0.604 |
| | | XB - AB | -0.8 | -2.655 | 0.024 | -0.455 |
| | RT (sec) | AY - XB | 0.039 | 10.270 | < 0.001 | 1.761 |
| | | AY - AB | 0.052 | 15.925 | < 0.001 | 2.731 |
| | | XB - AB | 0.014 | 6.294 | < 0.001 | 1.079 |
| 2 | Accuracy (%) | AY - XB | -9.0 | -8.509 | < 0.001 | -1.459 |
| | | AY - AB | -9.7 | -8.888 | < 0.001 | -1.524 |
| | | XB - AB | -0.6 | -3.992 | < 0.001 | -0.685 |
| | RT (sec) | AY - XB | 0.106 | 14.951 | < 0.001 | 2.564 |
| | | AY - AB | 0.126 | 15.698 | < 0.001 | 2.692 |
| | | XB - AB | 0.021 | 7.006 | < 0.001 | 1.202 |

***Note.*** Values in a are means across participants, with SDs in parentheses (n = 34 per experiment). Accuracy was computed from all formal trials, with missed responses and trials excluded as RT outliers counted as errors. RT was computed from the correct trials retained after trimming. Degrees of freedom and $p$ values in a are Greenhouse-Geisser corrected. In **b,** $p$ values were Holm-adjusted across the three comparisons within each experiment and measure, and Cohen’s $d$ is the mean difference divided by the SD of the differences.

**Supplementary Table 3.** Comparisons of accuracy and mean RT among CC, IC, CI and II probes in the GRT task

**a, Repeated-measures ANOVAs**

| Experiment | Measure | CC | IC | CI | II | $F$ | df | $p$ | $\eta p^2$ |
|---|---|---|---|---|---|---|---|---|---|
| 1 | Accuracy (%) | 65.0 (18.7) | 62.5 (18.0) | 57.5 (22.0) | 69.1 (19.4) | 2.555 | 2.403, 79.289 | 0.074 | 0.072 |
| | RT (sec) | 0.951 (0.110) | 1.071 (0.128) | 1.097 (0.137) | 1.043 (0.131) | 20.198 | 2.490, 82.179 | < 0.001 | 0.380 |
| 2 | Accuracy (%) | 71.0 (10.3) | 39.2 (11.4) | 67.9 (15.1) | 87.0 (9.8) | 119.931 | 2.603, 85.905 | < 0.001 | 0.784 |
| | RT (sec) | 0.801 (0.113) | 1.085 (0.154) | 0.915 (0.128) | 0.868 (0.122) | 81.936 | 2.813, 92.831 | < 0.001 | 0.713 |

**b, Paired comparisons**

| Experiment | Measure | Comparison | Mean difference | $t_{(33)}$ | Holm-adjusted $p$ | Cohen’s $d$ |
|---|---|---|---|---|---|---|
| 1 | Accuracy (%) | CC - IC | 2.5 | 0.679 | 0.762 | 0.116 |
| | | CC - CI | 7.5 | 1.543 | 0.662 | 0.265 |
| | | CC - II | -4.1 | -1.074 | 0.762 | -0.184 |

| Experiment | Measure | Comparison | Mean difference | $t_{(33)}$ | Holm-adjusted $p$ | Cohen’s $d$ |
|---|---|---|---|---|---|---|
| | | IC - CI | 5.0 | 1.336 | 0.762 | 0.229 |
| | | IC - II | -6.6 | -1.308 | 0.762 | -0.224 |
| | | CI - II | -11.6 | -2.641 | 0.075 | -0.453 |
| | RT (sec) | CC - IC | -0.120 | -5.959 | < 0.001 | -1.022 |
| | | CC - CI | -0.145 | -5.915 | < 0.001 | -1.014 |
| | | CC - II | -0.091 | -4.269 | 0.001 | -0.732 |
| | | IC - CI | -0.026 | -1.693 | 0.200 | -0.290 |
| | | IC - II | 0.028 | 1.527 | 0.200 | 0.262 |
| | | CI - II | 0.054 | 2.893 | 0.020 | 0.496 |
| 2 | Accuracy (%) | CC - IC | 31.8 | 13.206 | < 0.001 | 2.265 |
| | | CC - CI | 3.1 | 0.984 | 0.332 | 0.169 |
| | | CC - II | -16.0 | -6.516 | < 0.001 | -1.117 |
| | | IC - CI | -28.7 | -11.017 | < 0.001 | -1.889 |
| | | IC - II | -47.8 | -19.640 | < 0.001 | -3.368 |
| | | CI - II | -19.1 | -8.366 | < 0.001 | -1.435 |
| | RT (sec) | CC - IC | -0.284 | -14.790 | < 0.001 | -2.537 |
| | | CC - CI | -0.114 | -6.857 | < 0.001 | -1.176 |
| | | CC - II | -0.067 | -3.605 | 0.002 | -0.618 |
| | | IC - CI | 0.170 | 9.687 | < 0.001 | 1.661 |
| | | IC - II | 0.217 | 10.569 | < 0.001 | 1.812 |
| | | CI - II | 0.047 | 2.249 | 0.031 | 0.386 |

***Note.*** Values in **a** are means across participants, with SDs in parentheses (n = 34 per experiment). Accuracy was computed from all trials with a response, and RT from correct trials without trimming. Degrees of freedom and $p$ values in a are Greenhouse-Geisser corrected. In **b,** p values were Holm-adjusted across the six comparisons within each experiment and measure, and Cohen’s $d$ is the mean difference divided by the SD of the differences.

### Supplementary Note 1. Additional results of the control analyses

#### *Residual shape differences in AY probes*

In both experiments, AY responses were faster when the shape distance between the probe and the more similar memorized image was larger (Experiment 1: 1.9% shorter RTs per SD, 95% CI [0.6, 3.2]; Experiment 2: 2.7% shorter RTs per SD, 95% CI [0.4, 4.9]; 6416 and 5909 correct AY trials retained after trimming). Accuracy was analysed with a logistic generalized estimating equation grouped by participant, using all 6800 AY trials in each experiment, with missed responses and trials excluded as RT outliers counted as errors.

Accuracy increased with shape distance in Experiment 1 (odds ratio = 1.798 per SD, 95% CI [1.301, 2.485], $p < 0.001$) but not in Experiment 2 (odds ratio = 0.831, 95% CI [0.573, 1.204], $p = 0.328$).

In the median split, trials at the median were excluded (377 and 379 trials in Experiments 1 and 2, respectively). The median was used rather than the mean because the shape distances of some objects were skewed: the median placed 42% to 49% of each object's trials in the lower half, whereas the mean would have placed 36% to 62%, so that the lower half would have over-represented some objects. With the lower half of the AY trials (3002 and 2717 trials), capacity was limited in all 34 participants in Experiment 1. In Experiment 2, 15 participants showed limited capacity, 17 did not differ significantly from the UCIP model, and 2 showed super capacity.

Because $R_z$ depends on the number of trials, the $R_z$ values of the lower half (-24.971 and -8.449) cannot be compared directly with those of all trials. We therefore drew 200 random subsets of AY trials of nearly the same size within each probe object and recomputed $R_z$ for each (Experiment 1: mean = -25.705, 95% range -26.234 to -25.106; Experiment 2: mean = -9.127, 95% range -9.720 to -8.628). The lower half yielded a less negative $R_z$ than 198 and 197 of the 200 random subsets in Experiments 1 and 2, respectively. Residual shape differences thus made capacity appear slightly more limited, but did not account for the limited capacity.

#### ***Appearance differences at the basic level.***

In the appearance-matched comparisons, the intervals used ranged from 0.50 to 1.75 SD for CC vs IC (1831 CC and 3651 IC trials) and from 0.50 to 2.25 SD for CI vs II (4603 CI and 4034 II trials). Each participant's percentages were averaged over the intervals in which the participant had trials of both conditions. After matching, the mean appearance distances of the two conditions were almost identical (CC vs IC: 1.122 vs 1.124 SD; CI vs II: 1.365 vs 1.380 SD). We also tested whether the influence of identity on shape reports grew with the size of the appearance difference. Within each probe object, IC and II trials were split at the median appearance distance, excluding trials at the median (239 IC and 123 II trials). The percentage of shape reports did not differ between the two halves, although their appearance distances differed considerably (IC: 46.0% at 1.098 SD vs 45.6% at 1.729 SD, $t_{(33)} = -0.253$, $p = 0.802$; II: 89.8% at 1.257 SD vs 90.5% at 2.197 SD, $t_{(33)} = 0.753$, $p = 0.457$). Thus, the influence of identity on shape reports remained when appearance was matched and did not grow with the appearance difference.

**Supplementary Table 4.** Full statistical estimates for ANN-derived distance effects in Experiment 1

| Model | Representation | Distance summary | Accuracy prediction | RT prediction | Pattern |
| --- | --- | --- | --- | --- | --- |
| ResNet-50 | conv1 | Minimum | OR = 0.938, 95% CI [0.904, 0.973], Holm $p$ = 0.006 | $\beta$ = 0.012, 95% CI [0.007, 0.018], Holm $p$ < 0.001 | Higher distance predicted lower accuracy and slower RTs. |
| | | Mean | OR = 0.946, 95% CI [0.914, 0.978], Holm $p$ = 0.008 | $\beta$ = 0.013, 95% CI [0.008, 0.018], Holm $p$ < 0.001 | Higher distance predicted lower accuracy and slower RTs. |
| | | Maximum | OR = 0.960, 95% CI [0.932, 0.988], Holm $p$ = 0.031 | $\beta$ = 0.011, 95% CI [0.006, 0.016], Holm $p$ < 0.001 | Higher distance predicted lower accuracy and slower RTs. |
| | layer1 | Minimum | OR = 0.930, 95% CI [0.899, 0.962], Holm $p$ < 0.001 | $\beta$ = 0.015, 95% CI [0.010, 0.020], Holm $p$ < 0.001 | Higher distance predicted lower accuracy and slower RTs. |
| | | Mean | OR = 0.950, 95% CI [0.918, 0.983], Holm $p$ = 0.022 | $\beta$ = 0.015, 95% CI [0.009, 0.020], Holm $p$ < 0.001 | Higher distance predicted lower accuracy and slower RTs. |
| | | Maximum | OR = 0.968, 95% CI [0.938, 1.000], Holm $p$ = 0.070 | $\beta$ = 0.012, 95% CI [0.006, 0.017], Holm $p$ < 0.001 | Accuracy effect did not survive correction; higher distance predicted slower RTs. |
| | layer2 | Minimum | OR = 0.924, 95% CI [0.894, 0.956], Holm $p$ < 0.001 | $\beta$ = 0.017, 95% CI [0.012, 0.022], Holm $p$ < 0.001 | Higher distance predicted lower accuracy and slower RTs. |
| | | Mean | OR = 0.938, 95% CI [0.906, 0.971], Holm $p$ = 0.004 | $\beta$ = 0.016, 95% CI [0.011, 0.022], Holm $p$ < 0.001 | Higher distance predicted lower accuracy and slower RTs. |

| | | | | |
|---|---|---|---|---|
| | Maximum | OR = 0.958, 95% CI [0.926, 0.990], Holm $p$ = 0.043 | β = 0.013, 95% CI [0.008, 0.018], Holm $p$ < 0.001 | Higher distance predicted lower accuracy and slower RTs. |
| layer3 | Minimum | OR = 0.944, 95% CI [0.909, 0.981], Holm $p$ = 0.022 | β = 0.014, 95% CI [0.009, 0.018], Holm $p$ < 0.001 | Higher distance predicted lower accuracy and slower RTs. |
| | Mean | OR = 0.933, 95% CI [0.898, 0.969], Holm $p$ = 0.004 | β = 0.017, 95% CI [0.012, 0.022], Holm $p$ < 0.001 | Higher distance predicted lower accuracy and slower RTs. |
| | Maximum | OR = 0.936, 95% CI [0.904, 0.969], Holm $p$ = 0.002 | β = 0.016, 95% CI [0.011, 0.022], Holm $p$ < 0.001 | Higher distance predicted lower accuracy and slower RTs. |
| layer4 | Minimum | OR = 1.060, 95% CI [1.031, 1.091], Holm p < 0.001 | β = -0.004, 95% CI [-0.008, -0.001], Holm p = 0.077 | Higher distance predicted higher accuracy; RT effect did not survive correction. |
| | Mean | OR = 1.063, 95% CI [1.030, 1.097], Holm p = 0.002 | β = -0.003, 95% CI [-0.006, 0.001], Holm $p$ = 0.438 | Higher distance predicted higher accuracy; RT effect did not survive correction. |
| | Maximum | OR = 1.040, 95% CI [1.005, 1.076], Holm $p$ = 0.070 | β = 0.002, 95% CI [-0.002, 0.006], Holm $p$ = 0.695 | Neither accuracy nor RT effect survived correction. |
| avgpool | Minimum | OR = 1.060, 95% CI [1.031, 1.091], Holm $p$ < 0.001 | β = -0.004, 95% CI [-0.008, -0.001], Holm $p$ = 0.077 | Higher distance predicted higher accuracy; RT effect did not survive correction. |
| | Mean | OR = 1.063, 95% CI [1.030, 1.097], Holm $p$ = 0.002 | β = -0.003, 95% CI [-0.006, 0.001], Holm $p$ = 0.438 | Higher distance predicted higher accuracy; RT effect did not survive correction. |

| | | | | | |
|---|---|---|---|---|---|
| DINOv2 ViT-B/14 | | Maximum | OR = 1.040, 95% CI [1.005, 1.076], Holm $p$ = 0.070 | β = 0.002, 95% CI [-0.002, 0.006], Holm $p$ = 0.695 | Neither accuracy nor RT effect survived correction. |
| | CLS token | Minimum | OR = 1.040, 95% CI [1.004, 1.078], Holm $p$ = 0.084 | β = -0.002, 95% CI [-0.005, 0.002], Holm $p$ = 0.454 | Neither accuracy nor RT effect survived correction. |
| | | Mean | OR = 1.020, 95% CI [0.986, 1.056], Holm $p$ = 0.252 | β = 0.002, 95% CI [-0.002, 0.006], Holm $p$ = 0.454 | Neither accuracy nor RT effect survived correction. |
| | | Maximum | OR = 0.974, 95% CI [0.949, 1.000], Holm $p$ = 0.100 | β = 0.009, 95% CI [0.004, 0.014], Holm $p$ = 0.002 | Accuracy effect did not survive correction; higher distance predicted slower RTs. |
| | Patch mean | Minimum | OR = 0.950, 95% CI [0.914, 0.988], Holm $p$ = 0.038 | β = 0.008, 95% CI [0.004, 0.012], Holm $p$ < 0.001 | Higher distance predicted lower accuracy and slower RTs. |
| | | Mean | OR = 0.927, 95% CI [0.892, 0.962], Holm $p$ < 0.001 | β = 0.013, 95% CI [0.008, 0.017], Holm $p$ < 0.001 | Higher distance predicted lower accuracy and slower RTs. |
| | | Maximum | OR = 0.924, 95% CI [0.893, 0.956], Holm $p$ < 0.001 | β = 0.014, 95% CI [0.009, 0.019], Holm $p$ < 0.001 | Higher distance predicted lower accuracy and slower RTs. |
| Chinese-CLIP ViT-B/16 | Chinese-CLIP image | Minimum | OR = 0.959, 95% CI [0.923, 0.995], Holm $p$ = 0.027 | β = 0.010, 95% CI [0.004, 0.015], Holm $p$ < 0.001 | Higher distance predicted lower accuracy and slower RTs. |
| | | Mean | OR = 0.926, 95% CI [0.888, 0.966], Holm $p$ < 0.001 | β = 0.014, 95% CI [0.008, 0.021], Holm $p$ < 0.001 | Higher distance predicted lower accuracy and slower RTs. |

| | | | | | |
|---|---|---|---|---|---|
| | | Maximum | OR = 0.904, 95% CI [0.867, 0.942], Holm $p < 0.001$ | $\beta$ = 0.017, 95% CI [0.010, 0.023], Holm $p < 0.001$ | Higher distance predicted lower accuracy and slower RTs. |
| | Chinese-CLIP text | Minimum | OR = 0.927, 95% CI [0.901, 0.952], Holm $p < 0.001$ | $\beta$ = 0.010, 95% CI [0.005, 0.016], Holm $p < 0.001$ | Higher distance predicted lower accuracy and slower RTs. |
| | | Mean | OR = 0.913, 95% CI [0.884, 0.943], Holm $p < 0.001$ | $\beta$ = 0.014, 95% CI [0.008, 0.020], Holm $p < 0.001$ | Higher distance predicted lower accuracy and slower RTs. |
| | | Maximum | OR = 0.911, 95% CI [0.880, 0.943], Holm $p < 0.001$ | $\beta$ = 0.015, 95% CI [0.009, 0.022], Holm $p < 0.001$ | Higher distance predicted lower accuracy and slower RTs. |

***Note.*** Missed responses were defined from the response field only and excluded before within trial type centring, standardization, and model fitting. Accuracy models included all responded trials, including incorrect and correct responses (20133 trials from 34 participants), and used binomial GEE grouped by participant with an Independence working correlation and robust covariance. RT models included correct responded trials with non-missing positive RTs (12790 trials from 34 participants) and used OLS models of log-transformed RTs with participant-clustered robust standard errors; no latency cutoff was applied. Distance standardization used all responded trials, and CC was the reference trial type. Holm correction was applied separately across distance predictors for accuracy and RT within each model family. Layer4 and avgpool distances were identical because layer4 activations were spatially averaged, which is equivalent to the avgpool output; both rows are reported, and both were retained in the ResNet-50 Holm family (18 tests), which makes the correction slightly conservative.

**Supplementary Table 5.** Full statistical estimates for ANN-derived distance effects in Experiment 2

| Model | Representation | Distance summary | Accuracy prediction | RT prediction | Pattern |
|---|---|---|---|---|---|
| ResNet-50 | conv1 | Minimum | OR = 1.005, 95% CI [0.966, 1.046], Holm $p = 1.000$ | $\beta$ = 0.005, 95% CI [0.000, 0.010], Holm $p = 0.613$ | Neither accuracy nor RT effect survived correction. |

| | | | | |
|---|---|---|---|---|
| | Mean | OR = 1.012, 95% CI [0.969, 1.057], Holm p = 1.000 | β = 0.002, 95% CI [-0.002, 0.007], Holm p = 1.000 | Neither accuracy nor RT effect survived correction. |
| | Maximum | OR = 1.014, 95% CI [0.975, 1.053], Holm p = 1.000 | β = 0.000, 95% CI [-0.005, 0.005], Holm p = 1.000 | Neither accuracy nor RT effect survived correction. |
| | Minimum | OR = 1.033, 95% CI [0.981, 1.088], Holm p = 1.000 | β = 0.000, 95% CI [-0.006, 0.006], Holm p = 1.000 | Neither accuracy nor RT effect survived correction. |
| layer1 | Mean | OR = 1.051, 95% CI [0.998, 1.107], Holm p = 0.489 | β = 0.000, 95% CI [-0.006, 0.005], Holm p = 1.000 | Neither accuracy nor RT effect survived correction. |
| | Maximum | OR = 1.050, 95% CI [1.005, 1.099], Holm p = 0.309 | β = -0.001, 95% CI [-0.006, 0.005], Holm p = 1.000 | Neither accuracy nor RT effect survived correction. |
| | Minimum | OR = 1.019, 95% CI [0.963, 1.079], Holm p = 1.000 | β = -0.004, 95% CI [-0.010, 0.002], Holm p = 1.000 | Neither accuracy nor RT effect survived correction. |
| layer2 | Mean | OR = 1.047, 95% CI [0.994, 1.103], Holm p = 0.563 | β = -0.005, 95% CI [-0.011, 0.000], Holm p = 1.000 | Neither accuracy nor RT effect survived correction. |
| | Maximum | OR = 1.049, 95% CI [1.002, 1.099], Holm p = 0.387 | β = -0.005, 95% CI [-0.010, 0.000], Holm p = 1.000 | Neither accuracy nor RT effect survived correction. |
| layer3 | Minimum | OR = 1.094, 95% CI [1.029, 1.164], Holm p = 0.055 | β = 0.000, 95% CI [-0.007, 0.007], Holm p = 1.000 | Neither accuracy nor RT effect survived correction. |

| | | | | | |
|---|---|---|---|---|---|
| | | Mean | OR = 1.064, 95% CI [1.008, 1.122], Holm p = 0.264 | β = -0.002, 95% CI [-0.008, 0.004], Holm p = 1.000 | Neither accuracy nor RT effect survived correction. |
| | | Maximum | OR = 1.022, 95% CI [0.979, 1.066], Holm p = 1.000 | β = -0.002, 95% CI [-0.007, 0.002], Holm p = 1.000 | Neither accuracy nor RT effect survived correction. |
| | | Minimum | OR = 1.133, 95% CI [1.066, 1.203], Holm p < 0.001 | β = 0.000, 95% CI [-0.007, 0.007], Holm p = 1.000 | Higher distance predicted higher accuracy; RT effect did not survive correction. |
| | layer4 | Mean | OR = 1.141, 95% CI [1.077, 1.209], Holm p < 0.001 | β = -0.001, 95% CI [-0.007, 0.006], Holm p = 1.000 | Higher distance predicted higher accuracy; RT effect did not survive correction. |
| | | Maximum | OR = 1.055, 95% CI [1.017, 1.095], Holm p = 0.055 | β = -0.002, 95% CI [-0.006, 0.002], Holm p = 1.000 | Neither accuracy nor RT effect survived correction. |
| | | Minimum | OR = 1.133, 95% CI [1.066, 1.203], Holm p < 0.001 | β = 0.000, 95% CI [-0.007, 0.007], Holm p = 1.000 | Higher distance predicted higher accuracy; RT effect did not survive correction. |
| | avgpool | Mean | OR = 1.141, 95% CI [1.077, 1.209], Holm p < 0.001 | β = -0.001, 95% CI [-0.007, 0.006], Holm p = 1.000 | Higher distance predicted higher accuracy; RT effect did not survive correction. |
| | | Maximum | OR = 1.055, 95% CI [1.017, 1.095], Holm p = 0.055 | β = -0.002, 95% CI [-0.006, 0.002], Holm p = 1.000 | Neither accuracy nor RT effect survived correction. |
| DINOv2 ViT-B/14 | CLS token | Minimum | OR = 0.932, 95% CI [0.882, 0.985], Holm p = 0.065 | β = 0.008, 95% CI [0.000, 0.017], Holm p = 0.318 | Neither accuracy nor RT effect survived correction. |

| | | | | | |
| --- | --- | --- | --- | --- | --- |
| | | Mean | OR = 0.950, 95% CI [0.900, 1.003], Holm $p = 0.250$ | $\beta = 0.008$, 95% CI [0.000, 0.016], Holm $p = 0.318$ | Neither accuracy nor RT effect survived correction. |
| | | Maximum | OR = 1.051, 95% CI [1.022, 1.082], Holm $p = 0.004$ | $\beta = 0.002$, 95% CI [-0.004, 0.007], Holm $p = 0.916$ | Higher distance predicted higher accuracy; RT effect did not survive correction. |
| | Patch mean | Minimum | OR = 1.033, 95% CI [0.974, 1.096], Holm $p = 0.848$ | $\beta = 0.004$, 95% CI [-0.002, 0.011], Holm $p = 0.745$ | Neither accuracy nor RT effect survived correction. |
| | | Mean | OR = 1.017, 95% CI [0.973, 1.063], Holm $p = 0.893$ | $\beta = 0.004$, 95% CI [-0.003, 0.011], Holm $p = 0.745$ | Neither accuracy nor RT effect survived correction. |
| | | Maximum | OR = 0.991, 95% CI [0.959, 1.026], Holm $p = 0.893$ | $\beta = 0.002$, 95% CI [-0.003, 0.008], Holm $p = 0.916$ | Neither accuracy nor RT effect survived correction. |
| Chinese-CLIP ViT-B/16 | Chinese-CLIP image | Minimum | OR = 1.011, 95% CI [0.962, 1.063], Holm $p = 0.659$ | $\beta = 0.003$, 95% CI [-0.003, 0.009], Holm $p = 1.000$ | Neither accuracy nor RT effect survived correction. |
| | | Mean | OR = 1.033, 95% CI [0.987, 1.081], Holm $p = 0.386$ | $\beta = -0.004$, 95% CI [-0.011, 0.004], Holm $p = 1.000$ | Neither accuracy nor RT effect survived correction. |
| | | Maximum | OR = 1.040, 95% CI [1.001, 1.081], Holm $p = 0.234$ | $\beta = -0.008$, 95% CI [-0.015, -0.001], Holm $p = 0.111$ | Neither accuracy nor RT effect survived correction. |
| | Chinese-CLIP text | Minimum | OR = 1.188, 95% CI [1.101, 1.281], Holm $p < 0.001$ | $\beta = -0.001$, 95% CI [-0.008, 0.006], Holm $p = 1.000$ | Higher distance predicted higher accuracy; RT effect did not survive correction. |

| | | | | |
|---|---|---|---|---|
| | Mean | OR = 1.056, 95% CI [0.999, 1.116], Holm $p = 0.234$ | $\beta = 0.003$, 95% CI [-0.003, 0.009], Holm $p = 1.000$ | Neither accuracy nor RT effect survived correction. |
| | Maximum | OR = 0.971, 95% CI [0.935, 1.009], Holm $p = 0.386$ | $\beta = 0.004$, 95% CI [-0.002, 0.009], Holm $p = 0.853$ | Neither accuracy nor RT effect survived correction. |

***Note***. Missed responses were defined from the response field only and excluded before within trial type centring, standardization, and model fitting. Accuracy models included all responded trials, including incorrect and correct responses (20142 trials from 34 participants), and used binomial GEE grouped by participant with an Independence working correlation and robust covariance. RT models included correct responded trials with non-missing positive RTs (13363 trials from 34 participants) and used OLS models of log-transformed RTs with participant-clustered robust standard errors; no latency cutoff was applied. Distance standardization used all responded trials, and CC was the reference trial type. Holm correction was applied separately across distance predictors for accuracy and RT within each model family. Layer4 and avgpool distances were identical because layer4 activations were spatially averaged, which is equivalent to the avgpool output; both rows are reported, and both were retained in the ResNet-50 Holm family (18 tests), which makes the correction slightly conservative.

**Supplementary Table 6.** ResNet-50 joint models across distance summaries in Experiment 1

| Distance summary | Joint model | Predictor | Accuracy prediction | RT prediction | Interpretation |
|---|---|---|---|---|---|
| | conv1+layer4 | conv1 minimum distance | OR = 0.937, 95% CI [0.903, 0.973], Holm $p = 0.004$ | $\beta = 0.012$, 95% CI [0.007, 0.018], Holm $p < 0.001$ | Predicted lower accuracy and slower responses. |
| Minimum | conv1+layer4 | layer4 minimum distance | OR = 1.061, 95% CI [1.032, 1.091], Holm $p < 0.001$ | $\beta = -0.005$, 95% CI [-0.008, -0.001], Holm $p = 0.069$ | Predicted higher accuracy, but the RT effect did not survive Holm correction. |
| | layer1+layer4 | layer1 minimum distance | OR = 0.925, 95% CI [0.894, 0.956], Holm $p < 0.001$ | $\beta = 0.016$, 95% CI [0.011, 0.021], Holm $p < 0.001$ | Predicted lower accuracy and slower responses. |

| | | | | | |
|---|---|---|---|---|---|
| | layer1+layer4 | layer4 minimum distance | OR = 1.068, 95% CI [1.039, 1.098], Holm $p < 0.001$ | $\beta$ = -0.006, 95% CI [-0.009, -0.002], Holm $p = 0.013$ | Predicted higher accuracy and faster responses. |
| | layer2+layer4 | layer2 minimum distance | OR = 0.917, 95% CI [0.887, 0.948], Holm $p < 0.001$ | $\beta$ = 0.017, 95% CI [0.012, 0.023], Holm $p < 0.001$ | Predicted lower accuracy and slower responses. |
| | layer2+layer4 | layer4 minimum distance | OR = 1.072, 95% CI [1.042, 1.102], Holm $p < 0.001$ | $\beta$ = -0.006, 95% CI [-0.010, -0.003], Holm $p = 0.006$ | Predicted higher accuracy and faster responses. |
| | layer3+layer4 | layer3 minimum distance | OR = 0.929, 95% CI [0.893, 0.966], Holm $p = 0.002$ | $\beta$ = 0.015, 95% CI [0.011, 0.020], Holm $p < 0.001$ | Predicted lower accuracy and slower responses. |
| | layer3+layer4 | layer4 minimum distance | OR = 1.078, 95% CI [1.047, 1.110], Holm $p < 0.001$ | $\beta$ = -0.008, 95% CI [-0.011, -0.004], Holm $p = 0.001$ | Predicted higher accuracy and faster responses. |
| Mean | conv1+layer4 | conv1 mean distance | OR = 0.942, 95% CI [0.911, 0.973], Holm $p = 0.003$ | $\beta$ = 0.013, 95% CI [0.008, 0.018], Holm $p < 0.001$ | Predicted lower accuracy and slower responses. |
| | conv1+layer4 | layer4 mean distance | OR = 1.067, 95% CI [1.035, 1.101], Holm $p < 0.001$ | $\beta$ = -0.003, 95% CI [-0.007, 0.000], Holm $p = 0.163$ | Predicted higher accuracy, but the RT effect did not survive Holm correction. |
| | layer1+layer4 | layer1 mean distance | OR = 0.938, 95% CI [0.906, 0.971], Holm $p = 0.002$ | $\beta$ = 0.015, 95% CI [0.010, 0.021], Holm $p < 0.001$ | Predicted lower accuracy and slower responses. |
| | layer1+layer4 | layer4 mean distance | OR = 1.075, 95% CI [1.042, 1.109], Holm $p < 0.001$ | $\beta$ = -0.005, 95% CI [-0.009, -0.002], Holm $p = 0.014$ | Predicted higher accuracy and faster responses. |
| | layer2+layer4 | layer2 mean distance | OR = 0.924, 95% CI [0.892, 0.958], Holm $p < 0.001$ | $\beta$ = 0.017, 95% CI [0.012, 0.023], Holm $p < 0.001$ | Predicted lower accuracy and slower responses. |

| | | | | | |
|---|---|---|---|---|---|
| | layer2+layer4 | layer4 mean distance | OR = 1.079, 95% CI [1.045, 1.114], Holm $p < 0.001$ | $\beta$ = -0.006, 95% CI [-0.009, -0.002], Holm $p = 0.008$ | Predicted higher accuracy and faster responses. |
| | layer3+layer4 | layer3 mean distance | OR = 0.912, 95% CI [0.876, 0.950], Holm $p < 0.001$ | $\beta$ = 0.019, 95% CI [0.013, 0.024], Holm $p < 0.001$ | Predicted lower accuracy and slower responses. |
| | layer3+layer4 | layer4 mean distance | OR = 1.089, 95% CI [1.053, 1.125], Holm $p < 0.001$ | $\beta$ = -0.007, 95% CI [-0.011, -0.004], Holm $p < 0.001$ | Predicted higher accuracy and faster responses. |
| Maximum | conv1+layer4 | conv1 maximum distance | OR = 0.950, 95% CI [0.922, 0.979], Holm $p = 0.005$ | $\beta$ = 0.011, 95% CI [0.005, 0.016], Holm $p < 0.001$ | Predicted lower accuracy and slower responses. |
| | conv1+layer4 | layer4 maximum distance | OR = 1.050, 95% CI [1.014, 1.088], Holm $p = 0.007$ | $\beta$ = 0.000, 95% CI [-0.004, 0.004], Holm $p = 0.998$ | Predicted higher accuracy, but the RT effect did not survive Holm correction. |
| | layer1+layer4 | layer1 maximum distance | OR = 0.947, 95% CI [0.912, 0.982], Holm $p = 0.007$ | $\beta$ = 0.013, 95% CI [0.007, 0.018], Holm $p < 0.001$ | Predicted lower accuracy and slower responses. |
| | layer1+layer4 | layer4 maximum distance | OR = 1.062, 95% CI [1.022, 1.103], Holm $p = 0.007$ | $\beta$ = -0.003, 95% CI [-0.007, 0.002], Holm $p = 0.439$ | Predicted higher accuracy, but the RT effect did not survive Holm correction. |
| | layer2+layer4 | layer2 maximum distance | OR = 0.935, 95% CI [0.900, 0.971], Holm $p = 0.003$ | $\beta$ = 0.014, 95% CI [0.009, 0.019], Holm $p < 0.001$ | Predicted lower accuracy and slower responses. |
| | layer2+layer4 | layer4 maximum distance | OR = 1.067, 95% CI [1.026, 1.108], Holm $p = 0.005$ | $\beta$ = -0.003, 95% CI [-0.007, 0.001], Holm $p = 0.439$ | Predicted higher accuracy, but the RT effect did not survive Holm correction. |
| | layer3+layer4 | layer3 maximum distance | OR = 0.908, 95% CI [0.872, 0.945], Holm $p < 0.001$ | $\beta$ = 0.018, 95% CI [0.013, 0.024], Holm $p < 0.001$ | Predicted lower accuracy and slower responses. |

| | | | | | |
| --- | --- | --- | --- | --- | --- |
| | layer3+layer4 | layer4 maximum distance | OR = 1.080, 95% CI [1.038, 1.124], Holm $p = 0.002$ | $\beta = -0.005$, 95% CI [-0.009, -0.001], Holm $p = 0.142$ | Predicted higher accuracy, but the RT effect did not survive Holm correction. |

***Note.*** The joint models used the same trial-inclusion rules, within trial type centring, standardization, and model specifications as the single-predictor analyses. Each model included trial type, one conv1-layer3 distance predictor, and the corresponding layer4 predictor. Holm correction was applied separately across the 24 focal accuracy coefficients and the 24 focal RT coefficients from the 12 joint models; intercepts and trial-type covariates were not included in the correction families. These models test whether the two predictors retain associations when entered together; they do not directly test whether the two coefficients differ from each other. In all 12 models, earlier-layer distance predicted lower accuracy (5.0-9.2% lower odds per SD) and layer4 distance predicted higher accuracy (5.0-8.9% higher odds per SD; Holm-adjusted ps $\leqslant 0.007$).

**Supplementary Table 7.** Modulation of ResNet-50 distance effects by the conceptual and perceptual dimensions in Experiment 2

| Layer | Distance summary | Outcome | Conceptual match × distance | Perceptual match × distance | Conceptual × perceptual × distance | Trial-type slopes differ (3 df) |
| --- | --- | --- | --- | --- | --- | --- |
| conv1 | Minimum | Accuracy | Ratio = 0.953, 95% CI [0.861, 1.054], Holm $p = 1.000$ | Ratio = 0.919, 95% CI [0.844, 1.001], Holm $p = 0.687$ | Ratio = 0.747, 95% CI [0.631, 0.884], Holm $p = 0.007$ | $\chi^2(3) = 12.4$, Holm $p = 0.043$ |
| | | RT | $\Delta\beta = -0.006$, 95% CI [-0.021, 0.010], Holm $p = 1.000$ | $\Delta\beta = -0.005$, 95% CI [-0.015, 0.006], Holm $p = 1.000$ | $\Delta\beta = -0.001$, 95% CI [-0.031, 0.030], Holm $p = 1.000$ | $\chi^2(3) = 2.0$, Holm $p = 1.000$ |
| | Mean | Accuracy | Ratio = 1.080, 95% CI [0.983, 1.188], Holm $p = 0.878$ | Ratio = 0.953, 95% CI [0.883, 1.028], Holm $p = 1.000$ | Ratio = 0.790, 95% CI [0.672, 0.929], Holm $p = 0.036$ | $\chi^2(3) = 11.9$, Holm $p = 0.046$ |
| | | RT | $\Delta\beta = -0.001$, 95% CI [-0.014, 0.013], Holm $p = 1.000$ | $\Delta\beta = 0.008$, 95% CI [-0.002, 0.018], Holm $p = 1.000$ | $\Delta\beta = 0.016$, 95% CI [-0.005, 0.037], Holm $p = 1.000$ | $\chi^2(3) = 4.8$, Holm $p = 1.000$ |

| | | | | | | |
|---|---|---|---|---|---|---|
| | Maximum | Accuracy | Ratio = 1.134, 95% CI [1.038, 1.238], Holm p = 0.069 | Ratio = 0.947, 95% CI [0.877, 1.022], Holm p = 1.000 | Ratio = 0.830, 95% CI [0.719, 0.959], Holm p = 0.068 | $\chi^2(3) = 17.9$, Holm p = 0.005 |
| | | RT | $\Delta\beta$ = -0.001, 95% CI [-0.014, 0.012], Holm p = 1.000 | $\Delta\beta$ = 0.012, 95% CI [0.001, 0.023], Holm p = 0.447 | $\Delta\beta$ = 0.017, 95% CI [-0.005, 0.039], Holm p = 1.000 | $\chi^2(3) = 9.8$, Holm p = 0.260 |
| layer1 | Minimum | Accuracy | Ratio = 0.949, 95% CI [0.854, 1.055], Holm p = 1.000 | Ratio = 0.960, 95% CI [0.871, 1.059], Holm p = 1.000 | Ratio = 0.769, 95% CI [0.644, 0.920], Holm p = 0.036 | $\chi^2(3) = 9.4$, Holm p = 0.097 |
| | | RT | $\Delta\beta$ = -0.001, 95% CI [-0.016, 0.014], Holm p = 1.000 | $\Delta\beta$ = -0.002, 95% CI [-0.013, 0.010], Holm p = 1.000 | $\Delta\beta$ = -0.015, 95% CI [-0.043, 0.014], Holm p = 1.000 | $\chi^2(3) = 1.1$, Holm p = 1.000 |
| | Mean | Accuracy | Ratio = 0.970, 95% CI [0.877, 1.072], Holm p = 1.000 | Ratio = 1.049, 95% CI [0.975, 1.128], Holm p = 1.000 | Ratio = 0.781, 95% CI [0.683, 0.893], Holm p = 0.004 | $\chi^2(3) = 17.9$, Holm p = 0.005 |
| | | RT | $\Delta\beta$ = -0.001, 95% CI [-0.015, 0.012], Holm p = 1.000 | $\Delta\beta$ = 0.007, 95% CI [-0.005, 0.019], Holm p = 1.000 | $\Delta\beta$ = -0.007, 95% CI [-0.028, 0.013], Holm p = 1.000 | $\chi^2(3) = 1.7$, Holm p = 1.000 |
| | Maximum | Accuracy | Ratio = 0.964, 95% CI [0.873, 1.064], Holm p = 1.000 | Ratio = 1.105, 95% CI [1.034, 1.181], Holm p = 0.047 | Ratio = 0.779, 95% CI [0.682, 0.889], Holm p = 0.003 | $\chi^2(3) = 23.3$, Holm $p < 0.001$ |
| | | RT | $\Delta\beta$ = -0.004, 95% CI [-0.017, 0.009], Holm p = 1.000 | $\Delta\beta$ = 0.011, 95% CI [-0.002, 0.025], Holm p = 1.000 | $\Delta\beta$ = -0.007, 95% CI [-0.026, 0.013], Holm p = 1.000 | $\chi^2(3) = 2.7$, Holm p = 1.000 |
| layer2 | Minimum | Accuracy | Ratio = 0.972, 95% CI [0.889, 1.062], Holm p = 1.000 | Ratio = 0.950, 95% CI [0.879, 1.028], Holm p = 1.000 | Ratio = 0.830, 95% CI [0.706, 0.976], Holm p = 0.098 | $\chi^2(3) = 7.8$, Holm p = 0.150 |

| | | | | | | |
|---|---|---|---|---|---|---|
| | | RT | $\Delta\beta$ = -0.003, 95% CI [-0.019, 0.013], Holm p = 1.000 | $\Delta\beta$ = 0.008, 95% CI [-0.002, 0.018], Holm p = 1.000 | $\Delta\beta$ = -0.009, 95% CI [-0.038, 0.020], Holm p = 1.000 | $\chi^2(3)$ = 3.2, Holm p = 1.000 |
| | Mean | Accuracy | Ratio = 0.933, 95% CI [0.853, 1.020], Holm p = 0.904 | Ratio = 1.041, 95% CI [0.967, 1.121], Holm p = 1.000 | Ratio = 0.792, 95% CI [0.678, 0.924], Holm p = 0.031 | $\chi^2(3)$ = 17.4, Holm p = 0.005 |
| | | RT | $\Delta\beta$ = -0.004, 95% CI [-0.018, 0.010], Holm p = 1.000 | $\Delta\beta$ = 0.008, 95% CI [-0.002, 0.019], Holm p = 1.000 | $\Delta\beta$ = 0.002, 95% CI [-0.021, 0.024], Holm p = 1.000 | $\chi^2(3)$ = 2.5, Holm p = 1.000 |
| | Maximum | Accuracy | Ratio = 0.930, 95% CI [0.855, 1.011], Holm p = 0.811 | Ratio = 1.093, 95% CI [1.015, 1.177], Holm p = 0.263 | Ratio = 0.827, 95% CI [0.714, 0.958], Holm p = 0.068 | $\chi^2(3)$ = 19.7, Holm p = 0.002 |
| | | RT | $\Delta\beta$ = -0.004, 95% CI [-0.016, 0.009], Holm p = 1.000 | $\Delta\beta$ = 0.008, 95% CI [-0.004, 0.019], Holm p = 1.000 | $\Delta\beta$ = 0.005, 95% CI [-0.013, 0.023], Holm p = 1.000 | $\chi^2(3)$ = 2.3, Holm p = 1.000 |
| layer3 | Minimum | Accuracy | Ratio = 0.860, 95% CI [0.761, 0.972], Holm p = 0.192 | Ratio = 1.032, 95% CI [0.927, 1.149], Holm p = 1.000 | Ratio = 0.766, 95% CI [0.635, 0.925], Holm p = 0.038 | $\chi^2(3)$ = 17.3, Holm p = 0.005 |
| | | RT | $\Delta\beta$ = -0.001, 95% CI [-0.017, 0.015], Holm p = 1.000 | $\Delta\beta$ = 0.004, 95% CI [-0.007, 0.016], Holm p = 1.000 | $\Delta\beta$ = -0.002, 95% CI [-0.028, 0.024], Holm p = 1.000 | $\chi^2(3)$ = 0.8, Holm p = 1.000 |
| | Mean | Accuracy | Ratio = 0.882, 95% CI [0.791, 0.983], Holm p = 0.251 | Ratio = 1.045, 95% CI [0.946, 1.155], Holm p = 1.000 | Ratio = 0.853, 95% CI [0.704, 1.033], Holm p = 0.313 | $\chi^2(3)$ = 10.9, Holm p = 0.062 |
| | | RT | $\Delta\beta$ = 0.006, 95% CI [-0.009, 0.021], Holm p = 1.000 | $\Delta\beta$ = -0.001, 95% CI [-0.012, 0.011], Holm p = 1.000 | $\Delta\beta$ = 0.009, 95% CI [-0.014, 0.033], Holm p = 1.000 | $\chi^2(3)$ = 1.5, Holm p = 1.000 |

| | | | | | | |
|---|---|---|---|---|---|---|
| | Maximum | Accuracy | Ratio = 0.924, 95% CI [0.851, 1.003], Holm $p = 0.592$ | Ratio = 1.040, 95% CI [0.959, 1.129], Holm $p = 1.000$ | Ratio = 0.978, 95% CI [0.835, 1.147], Holm $p = 1.000$ | $\chi^2(3) = 4.7$, Holm $p = 0.385$ |
| | | RT | $\Delta\beta = 0.010$, 95% CI [-0.002, 0.022], Holm $p = 1.000$ | $\Delta\beta = -0.005$, 95% CI [-0.015, 0.005], Holm $p = 1.000$ | $\Delta\beta = 0.014$, 95% CI [-0.006, 0.034], Holm $p = 1.000$ | $\chi^2(3) = 6.5$, Holm $p = 1.000$ |
| layer4 / avgpool | Minimum | Accuracy | Ratio = 0.807, 95% CI [0.734, 0.887], Holm $p < 0.001$ | Ratio = 0.983, 95% CI [0.896, 1.079], Holm $p = 1.000$ | Ratio = 0.691, 95% CI [0.564, 0.848], Holm $p = 0.005$ | $\chi^2(3) = 42.7$, Holm $p < 0.001$ |
| | | RT | $\Delta\beta = -0.006$, 95% CI [-0.020, 0.008], Holm $p = 1.000$ | $\Delta\beta = 0.013$, 95% CI [0.001, 0.026], Holm $p = 0.471$ | $\Delta\beta = 0.011$, 95% CI [-0.021, 0.043], Holm $p = 1.000$ | $\chi^2(3) = 5.7$, Holm $p = 1.000$ |
| | Mean | Accuracy | Ratio = 0.852, 95% CI [0.780, 0.931], Holm $p = 0.006$ | Ratio = 0.996, 95% CI [0.923, 1.074], Holm $p = 1.000$ | Ratio = 0.693, 95% CI [0.574, 0.836], Holm $p = 0.002$ | $\chi^2(3) = 32.4$, Holm $p < 0.001$ |
| | | RT | $\Delta\beta = 0.002$, 95% CI [-0.011, 0.015], Holm $p = 1.000$ | $\Delta\beta = 0.013$, 95% CI [0.001, 0.025], Holm $p = 0.431$ | $\Delta\beta = 0.029$, 95% CI [0.002, 0.055], Holm $p = 0.454$ | $\chi^2(3) = 10.2$, Holm $p = 0.234$ |
| | Maximum | Accuracy | Ratio = 0.985, 95% CI [0.924, 1.049], Holm $p = 1.000$ | Ratio = 1.006, 95% CI [0.949, 1.068], Holm $p = 1.000$ | Ratio = 0.948, 95% CI [0.810, 1.109], Holm $p = 1.000$ | $\chi^2(3) = 0.7$, Holm $p = 0.875$ |
| | | RT | $\Delta\beta = 0.008$, 95% CI [-0.002, 0.019], Holm $p = 1.000$ | $\Delta\beta = 0.003$, 95% CI [-0.006, 0.011], Holm $p = 1.000$ | $\Delta\beta = 0.030$, 95% CI [0.011, 0.050], Holm $p = 0.040$ | $\chi^2(3) = 13.4$, Holm $p = 0.058$ |

***Note.*** Estimates are from the trial-type modulation models (Methods). Conceptual match × distance is the difference in the distance slope between same identity (CC, CI) and different identity (IC, II) trials; perceptual match × distance is the difference between same-shape (CC, IC) and different-shape (CI, II) trials; conceptual × perceptual × distance is the difference of differences, (CC - CI) - (IC - II), on the log-odds or log-

RT scale. For accuracy, effects are ratios of odds ratios: values below 1 indicate a less positive (more negative) distance slope when the probe matches on that dimension. For RT, $\Delta\beta$ is the difference in log-RT slopes: values above 0 indicate a more positive slope (stronger slowing with distance) when the probe matches. The joint Wald test (3 df) jointly tests whether the distance slope differs across the four trial types. Holm correction was applied separately for accuracy and RT, for each term, across the 15 layer × distance-summary models.

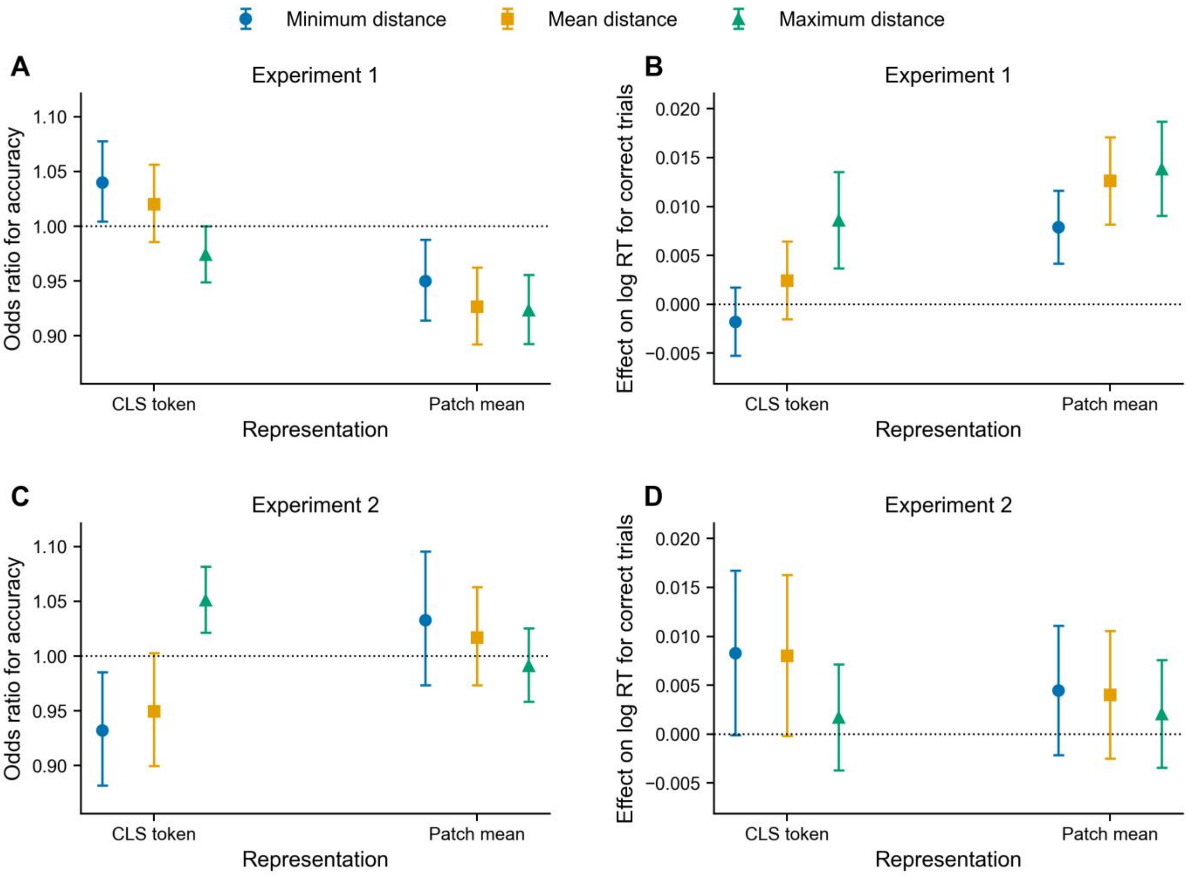



**Supplementary Fig. 1. Associations between DINOv2 representational distances and human recognition performance.** **a, b,** Associations with accuracy and correct-response RT, respectively, in Experiment 1. **c, d,** Corresponding associations in Experiment 2. Points in a and c show odds ratios from binomial generalized estimating equations for accuracy; values below and above 1 indicate that greater distance predicted lower and higher odds of a correct response, respectively. Points in b and d show regression coefficients from linear models of log-transformed RTs on correct trials; positive and negative values indicate longer and shorter RTs, respectively. Blue circles, orange squares and green triangles denote the minimum, mean and maximum, respectively, of the two probe-to-memorized cosine distances. All models included GRT trial type. For both outcomes, missed responses were excluded before distance predictors were centred within trial type and standardized across all responded formal trials. Accuracy models were fitted to this full responded-trial sample, whereas RT models were subsequently restricted to correct responded trials with non-missing positive RTs; no latency cutoff was applied. Error bars show participant-clustered 95% confidence intervals, and horizontal dotted lines mark the null values of 1 for odds ratios and 0 for RT coefficients. Confidence intervals were not adjusted for multiplicity; inferential conclusions were based on Holm-adjusted p values reported in Supplementary Tables 4 and 5. Models were fitted separately for the two experiments. Each point was estimated from a separate model for the corresponding representation and distance summary; connecting lines serve only as visual guides. CLS token and patch-mean representations were extracted from DINOv2 ViT-B/14, as described in Methods.

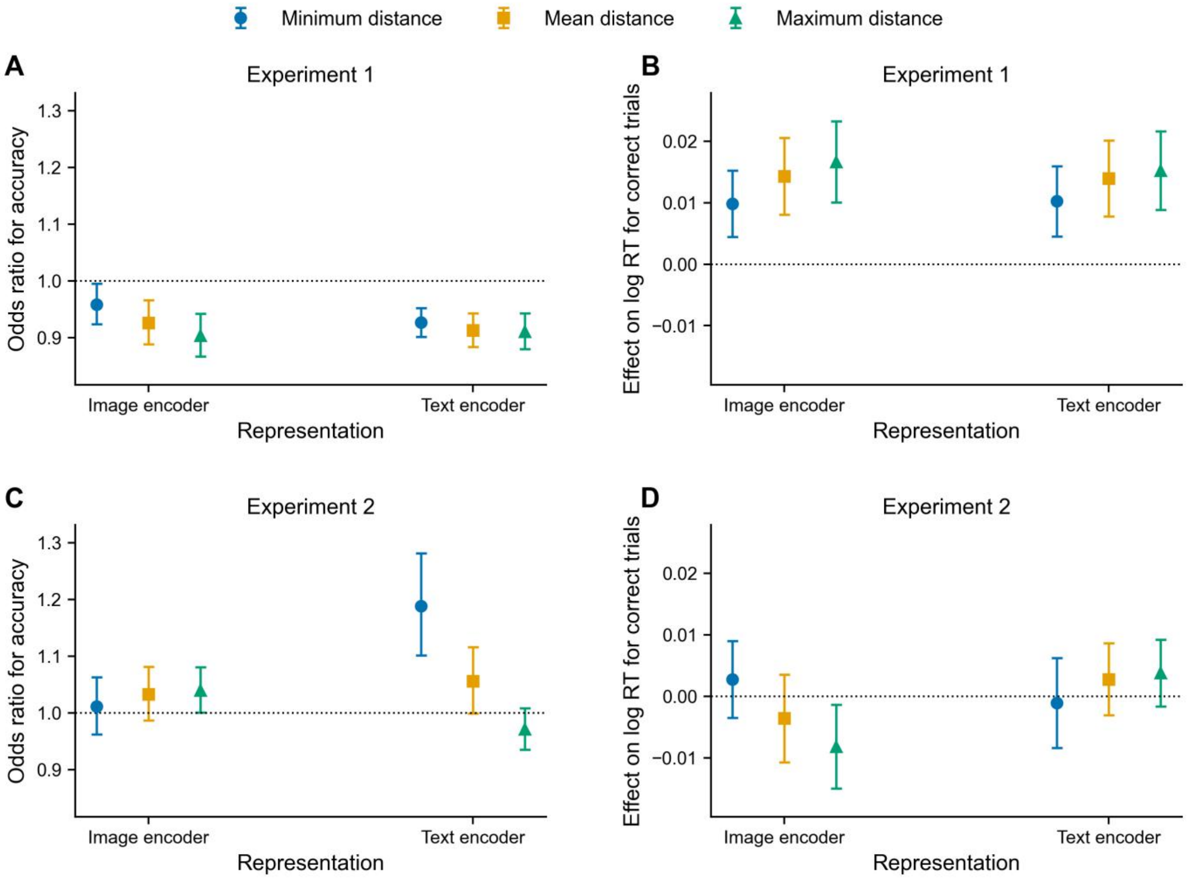


**Supplementary Fig. 2. Associations between Chinese-CLIP representational distances and human recognition performance. a, b,** Associations with accuracy and correct-response RT, respectively, in Experiment 1. **c, d,** Corresponding associations in Experiment 2. Points in a and c show odds ratios from binomial generalized estimating equations for accuracy; values below and above 1 indicate that greater distance predicted lower and higher odds of a correct response, respectively. Points in b and d show regression coefficients from linear models of log-transformed RTs on correct trials; positive and negative values indicate longer and shorter RTs, respectively. Blue circles, orange squares and green triangles denote the minimum, mean and maximum, respectively, of the two probe-to-memorized cosine distances. All models included GRT trial type. For both outcomes, missed responses were excluded before distance predictors were centred within trial type and standardized across all responded formal trials. Accuracy models were fitted to this full responded-trial sample, whereas RT models were subsequently restricted to correct responded trials with non-missing positive RTs; no latency cutoff was applied. Error bars show participant-clustered 95% confidence intervals, and horizontal dotted lines mark the null values of 1 for odds ratios and 0 for RT coefficients. Confidence intervals were not adjusted for multiplicity; inferential conclusions were based on Holm-adjusted $p$ values reported in Supplementary Tables 4 and 5. Models were fitted separately for the two experiments. Each point was estimated from a separate model for the corresponding representation and distance summary; connecting lines serve only as visual guides. Chinese-CLIP image and text representations were extracted from Chinese-CLIP ViT-B/16; because these embeddings are visual-language aligned, associations involving the text representation should not be interpreted as visual-shape effects.

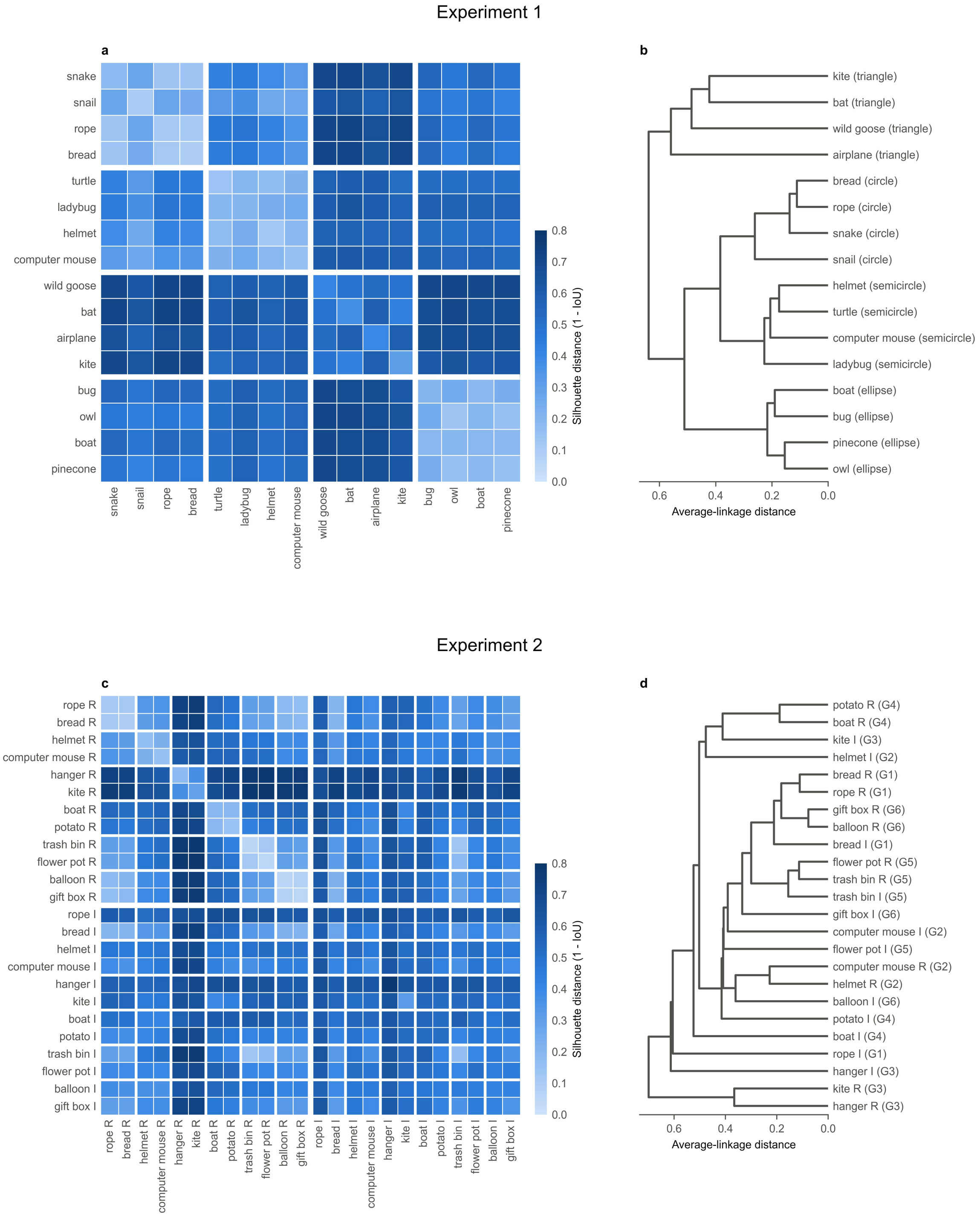


**Supplementary Fig. 3. Silhouette distances between objects. a,** Silhouette distance (1 - IoU, where IoU is the intersection over union of the two silhouettes) between each pair of objects in Experiment 1, averaged over all pairs of images. Objects are ordered by shape class, with animate objects first. **b,** Hierarchical clustering of the distances in a (average linkage). The shape class of each object is shown in parentheses. The objects clustered by shape class regardless of animacy. **c, d,** Same as a and b for Experiment 2. R and I denote the regular and irregular shape variants, and G denotes the group of two object identities. Memorized images were always regular, and irregular variants served only as probes with a different shape. The regular variants of the two objects in each group clustered together, whereas the irregular variants did not form consistent clusters, because they were selected to differ in shape from the regular variants and not to resemble one another.

**Supplementary Note 2.** Stimulus-screening task.

To determine whether participants viewed the regular and irregular images as the same objects, we asked an independent group of five participants to complete a semantic arrangement task. The task consisted of six trials, one for each shape group. Each trial included 16 images showing two different objects. Each object was shown in regular and irregular forms, with four images of each form. Participants arranged the images within a circular area according to what the objects represented. Images representing semantically similar objects were placed closer together, whereas those representing different objects were placed farther apart. Participants were instructed to base their arrangements solely on whether the images represented the same object identity regardless of visual shape. The order of the six shape groups and the starting positions of the images were randomized separately for each participant.

For each participant and shape group, Euclidean distances were calculated from the final two-dimensional image coordinates, expressed in PsychoPy height units. Pairwise distances were first classified according to whether the images depicted the same or different object identities, irrespective of visual regularity, yielding 56 same-identity and 64 different-identity distances per participant and shape group. After averaging across the six shape groups within each participant, the mean identity-separation score, defined as the mean different-identity distance minus the mean same-identity distance, was 0.490 ($SD = 0.024$), reflecting a mean same-identity distance of 0.026 ($SD = 0.005$) and a mean different-identity distance of 0.516 ($SD = 0.023$). The identity-separation score was positive in all 30 participant-by-shape comparisons (see Supplementary Table 8 for the breakdown by shape group).

A second analysis tested identity correspondence specifically across regularity. For each participant and shape group, the 32 distances between same-identity images from the regular and irregular conditions were compared with the 32 distances between different-identity images within the same regularity condition. After averaging across shape groups within each participant, the former distances had a mean of 0.028 ($SD = 0.007$), whereas the latter had a mean of 0.516 ($SD = 0.023$). The corresponding mean contrast was 0.488 ($SD = 0.025$) and was again positive in all 30 participant-by-shape comparisons, supporting the conclusion that the regular and irregular variants were grouped according to object identity rather than visual regularity.

**Supplementary Table 8.** Semantic-arrangement distances confirming identity correspondence between regular and irregular shape variants, by shape group.

| Shape | Same-object *M* (*SD*) | Different-object *M* (*SD*) | *Mean* Δ | *Minimum* Δ | Δ > 0 |
| --- | --- | --- | --- | --- | --- |
| s1 | 0.032 (0.029) | 0.527 (0.023) | 0.495 | 0.406 | 5/5 |
| s2 | 0.029 (0.013) | 0.543 (0.005) | 0.514 | 0.502 | 5/5 |
| s3 | 0.031 (0.031) | 0.528 (0.036) | 0.497 | 0.398 | 5/5 |
| s4 | 0.029 (0.017) | 0.546 (0.011) | 0.517 | 0.482 | 5/5 |
| s5 | 0.018 (0.007) | 0.497 (0.056) | 0.479 | 0.422 | 5/5 |
| s6 | 0.018 (0.004) | 0.457 (0.074) | 0.439 | 0.348 | 5/5 |

***Note***. Same-object *M* (*SD*) and Different-object *M* (*SD*) give the mean (and standard deviation) arrangement distance across the five participants for images depicting the same versus different object identity within each shape group. Mean $\Delta$ and Minimum $\Delta$ give the mean and smallest identity-separation score (different-object distance minus same-object distance) observed across participants for that shape group. $\Delta > 0$ indicates the number of participants (out of 5) for whom the identity-separation score was positive.
